# A kinetic threshold governs ultrashort DNA preservation in bone mineral

**DOI:** 10.64898/2026.12.01.770264

**Authors:** Veer Vikram Singh, Naresh Kumar, Richard L. Kimber, Florian Exler, Ron Pinhasi, Stephan M. Kraemer

## Abstract

Ancient DNA from skeletal remains has revolutionized our understanding of evolution and paleoecosystems. Yet why ultrashort fragments, typically <100 base pairs, dominate skeletal remains up to ∼1.2 million years old across diverse depositional settings remains unexplained. Here, we show that adsorption to the bone mineral hydroxyapatite imposes a length-dependent kinetic threshold on enzymatic DNA degradation. In solution, degradation rates remain nonzero at all fragment lengths, whereas adsorption to hydroxyapatite lowers rates ∼100-fold and imposes a threshold at ∼45 base pairs, below which degradation is strongly suppressed. This threshold aligns with fragment lengths characteristic of ancient DNA assemblages. Adsorption to mineral surfaces therefore does not simply slow DNA degradation, but selectively protects ultrashort fragments, providing a mechanistic explanation for their persistence in ancient archives.

## Main Text

Ancient DNA (aDNA) recovered from fossil bones and teeth provides a unique molecular window into paleoecosystems and has revolutionized our understanding of vertebrate evolution (*1–4*), extinction (*5*), population dynamics (*1*, *5*), migration (*6*) and species interactions (*5*, *7*). In living vertebrate cells, DNA typically ranges from ∼16 kilobase pairs in mitochondrial genomes to millions of base pairs (bp) in nuclear chromosomes (*8*, *9*), but fragments rapidly following cell death, compromising genetic integrity (*10–12*). Yet, small amounts of DNA can persist in bones and teeth for over a million years (*2*) and are consistently enriched in ultrashort fragments, often <100 bp (*10*, *13*), irrespective of sample age or depositional environment, from permafrost (*2*) and temperate caves (*14*) to arid sites (*15*). Although postmortem fragmentation is initially rapid, it appears to slow once fragments reach a threshold length, as the typical length of these fragments in skeletal remains changes little with sample age (*10*, *16*). The persistent enrichment of ultrashort fragments presents a fundamental mechanistic paradox: under random cleavage, in which every bond is equally susceptible regardless of fragment length, short fragments generated from longer molecules should remain vulnerable to further cleavage, ultimately eliminating even the smallest molecules. Their selective persistence therefore suggests that degradation becomes increasingly constrained as fragments shorten, which random fragmentation alone cannot explain.

The initial rapid fragmentation after cell death is driven largely by hydrolysis mediated by intracellular nucleases released during cell autolysis (*11*, *16*). As tissues become more exposed to the external environment, DNA fragmentation can proceed through multiple mechanisms, including oxidation, abiotic and enzymatic hydrolysis (*11*). However, the rates and extent of fragmentation via oxidation and abiotic hydrolysis remain variable and strongly depend on the surrounding physicochemical conditions. For instance, abiotic hydrolysis via depurination followed by β-elimination (*11*, *17*) accounts for only 10–40% of fragmentation in ancient samples (*11*) despite being considered a major source of aDNA fragmentation. Oxidative strand breaks, while rapid, require specific chemical environments, such as redox oscillation or photosensitized dissolved organic matter (*18*). In contrast, extracellular microbial nucleases are ubiquitous in near-surface environments and provide a persistent source of biotic fragmentation over extended timescales (*19*, *20*). Therefore, the long-term persistence of DNA may critically depend on processes that limit its accessibility to nuclease-mediated hydrolysis. Skeletal remains are major reservoirs of aDNA, yet the extent to which interactions with their mineral matrix, primarily hydroxyapatite, contribute to DNA preservation remains poorly understood (*21–23*). Hydroxyapatite efficiently adsorbs DNA through multiple mechanisms, including electrostatic binding, cation bridging and ion exchange (*24*, *25*). Adsorbed DNA exhibits enhanced protection, particularly against nuclease-mediated hydrolysis (*26–28*). Previous studies investigating protection, however, have used kilobase-pair-scale genomic or plasmid DNA (*26*, *27*), far longer than typical aDNA fragments, and have not addressed the fragment-length dependence of enzymatic hydrolysis kinetics on hydroxyapatite surfaces. Although fragment length governs DNA adsorption dynamics on hydroxyapatite, favoring shorter fragments (*29*), it remains unclear whether adsorption merely slows degradation uniformly across all fragment lengths or fundamentally alters the length dependence of degradation.

Here, we treat DNA preservation as an interfacial process governed by the coupled interactions among DNA, mineral surfaces and nucleases. We used DNase I, a model sequence-nonspecific endonuclease widely applied to study DNA protection at mineral surfaces (*26*, *27*, *30*), with PCR-amplified DNA fragments of defined lengths (70–400 bp) and biomimetic hydroxyapatite (materials and methods; figs. S1 to S8; tables S1 to S3). We first establish the intrinsic relationship between DNA fragment length and enzymatic hydrolysis in solution and then demonstrate how adsorption to hydroxyapatite fundamentally alters it. We show that adsorption does not uniformly slow DNA degradation; instead, it transforms stochastic degradation into length-selective preservation, with hydrolysis strongly suppressed below a characteristic fragment length. We also discuss how these findings may translate to natural skeletal tissues, whose composition varies among tissue types and taxa. Together, our findings establish a mechanistic basis for the selective preservation of ultrashort DNA in skeletal remains and point to mineral-mediated protection as a potentially widespread mechanism in mineral-rich sediments and other environmental archives.

### Aqueous-phase DNA degradation

The results of aqueous-phase enzymatic hydrolysis of DNA by DNase I are shown in Fig. 1. A rapid decline in the 1000 bp peak height compared to the 99 bp peaks on electropherograms (Fig. 1, A and B) indicates faster degradation of longer DNA fragments. We quantified enzymatic hydrolysis rates using quantitative polymerase chain reaction (qPCR). qPCR analysis requires complete template integrity, where a single hydrolytic cleavage anywhere within a DNA fragment prevents its amplification, allowing detection of only fully intact fragments. Enzymatic hydrolysis of 70–400 bp fragments follows overall second-order kinetics—first order with respect to both DNA and DNase I concentrations under our experimental conditions (Eq. 1; see materials and methods for detailed kinetic derivation).

**Fig. 1.**
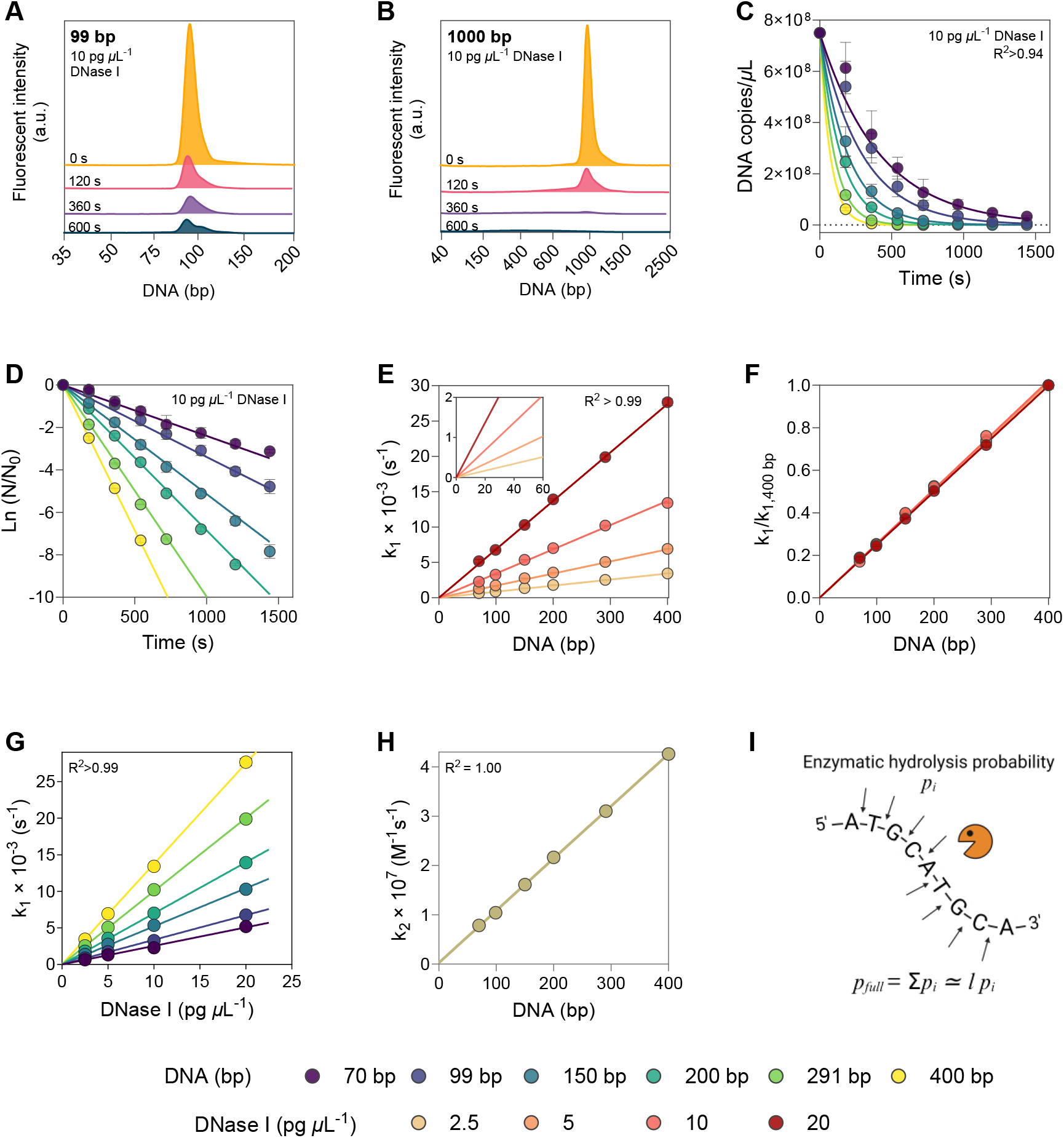
Fast length-dependent enzymatic hydrolysis of aqueous-phase DNA. Electropherograms show hydrolysis of 99 bp **(A)** and 1000 bp **(B)** over time. Quantification of intact DNA by qPCR over time on linear **(C)** and log-normalized scale **(D)** reveals pseudo-first-order kinetics with respect to DNA concentration. Linear scaling of the pseudo-first-order rate constant (k_1,aq_) with DNA fragment length highlights the intercept near the origin, i.e., k_1,aq_ = 0 for 0 bp **(E)**. k_1,aq_ values normalized to 400 bp across all DNase I loadings show an intrinsic scaling of k_1,aq_ with fragment length **(F)**. k_1,aq_ also scales linearly with DNase I concentration **(G)**. Overall, the second-order rate constant (k_2,aq_) also exhibits a similar linear dependence on DNA fragment length **(H)**. Extrapolation of both rate constants to zero at 0 bp indicates that no fragment length is intrinsically protected. Schematic representation showing hydrolysis probability of DNA of length l (bp) is equal to the sum of probability of individual phosphodiester bond hydrolysis, assuming no nucleobase specificity (adapted from (31)) **(I)**. All curves are derived from the second-order kinetic model. All experiments were performed in duplicate (n = 2). Symbols represent the mean, and error bars indicate the measurement range for (C, D) and the standard error of fitted rate constants (E to H).

At a given DNase I concentration, the concentration of intact DNA fragments decreases exponentially with time (Fig. 1C), following a pseudo-first-order rate law. The slope of the natural logarithm of normalized intact DNA concentrations over time represents the pseudo-first-order rate constants (k_1,aq_; Fig. 1D). k_1,aq_ scales linearly with DNA fragment length at all DNase I concentrations (Fig. 1E) and with DNase I concentration for all fragment lengths (Fig. 1G). The relative scaling of k_1,aq_ with fragment length remains independent of DNase I loading, as shown by closely matching normalized k_1,aq_ values (k_1,aq_/k_1,400 bp,aq_; Fig. 1F). The second-order rate constants (k_2,aq_) show a similar trend, scaling linearly with DNA fragment length (Fig. 1H).

Unconstrained linear regressions of k_1,aq_ and k_2,aq_ against DNA fragment length yielded x-intercepts indistinguishable from the origin (95% confidence intervals included 0 bp, fig. S9). We therefore described aqueous-phase hydrolysis using the second-order rate law (Eq. 1), generalized into a length-dependent kinetic model by taking k_2,aq_ as directly proportional to DNA fragment length (Eq. 2; Fig. 1H), where k^′^_2,aq_ = (1.06 ± 0.01) × 10^5^ M^−1^ s^−1^ bp^−1^ and *l* is DNA fragment length in bp.

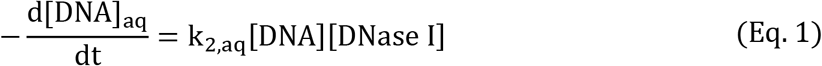

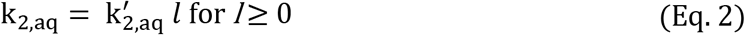

This striking linear correlation of k_1,aq_ and k_2,aq_ with DNA fragment length stems from the intrinsic polymeric nature of DNA. The number of phosphodiester bonds per fragment, each representing a potential cleavage site, increases linearly with fragment length. As qPCR analysis requires complete template integrity, even a single hydrolytic break renders a fragment undetectable, effectively coupling hydrolytic probability (Fig. 1I) and, consequently, the hydrolysis rate constants to DNA fragment length (*31*). The DNA fragments used in this study had varying sequences and slightly different overall nucleobase composition (GC content 52.5–58.7%; table S2). The linear scaling of rate constants with DNA fragment length, despite these minor differences, is consistent with DNase I cleavage independent of the nucleotide sequences used here.

Certain caveats should be considered. For example, efficient substrate binding and hydrolysis by DNase I require interaction with the minor groove of double-stranded DNA spanning at least 6 bp (*32*). Because short oligomers exhibit lower melting temperatures (*33*), which disrupt the double-helical structure suitable for DNase I recognition, hydrolysis of such short oligomers (<6 bp) is likely to be markedly hindered but cannot be measured given the limitations of our analytical approach. Therefore, the intercept near the origin (k_1,aq_ and k_2,aq_→ 0 at *l* → 0) may exhibit a minor offset. However, given the low information content of such oligomers, their possible stability would be of little interest for paleoecological contexts.

### Enhanced protection of adsorbed ultrashort DNA fragments

DNA adsorption to hydroxyapatite confers striking resistance to enzymatic hydrolysis (Fig. 2). At 20 pg *µ*L⁻¹, the highest DNase I concentration tested in aqueous-phase experiments (Fig. 1), all adsorbed DNA fragment lengths showed negligible loss over 1 h, whereas, in the absence of minerals, all fragments degraded below the limit of quantification within 30 min, as modeled under the second-order kinetic framework established earlier (Fig. 2A). Resolving length-dependent hydrolysis of adsorbed DNA required 250–2000 pg *µ*L⁻¹ DNase I, corresponding to 12.5–100-fold higher concentrations than the maximum used in aqueous-phase experiments. Surface hydrolysis, nevertheless, retained first-order dependence on both DNA and DNase I concentrations, consistent with an overall second-order rate law.

**Fig. 2.**
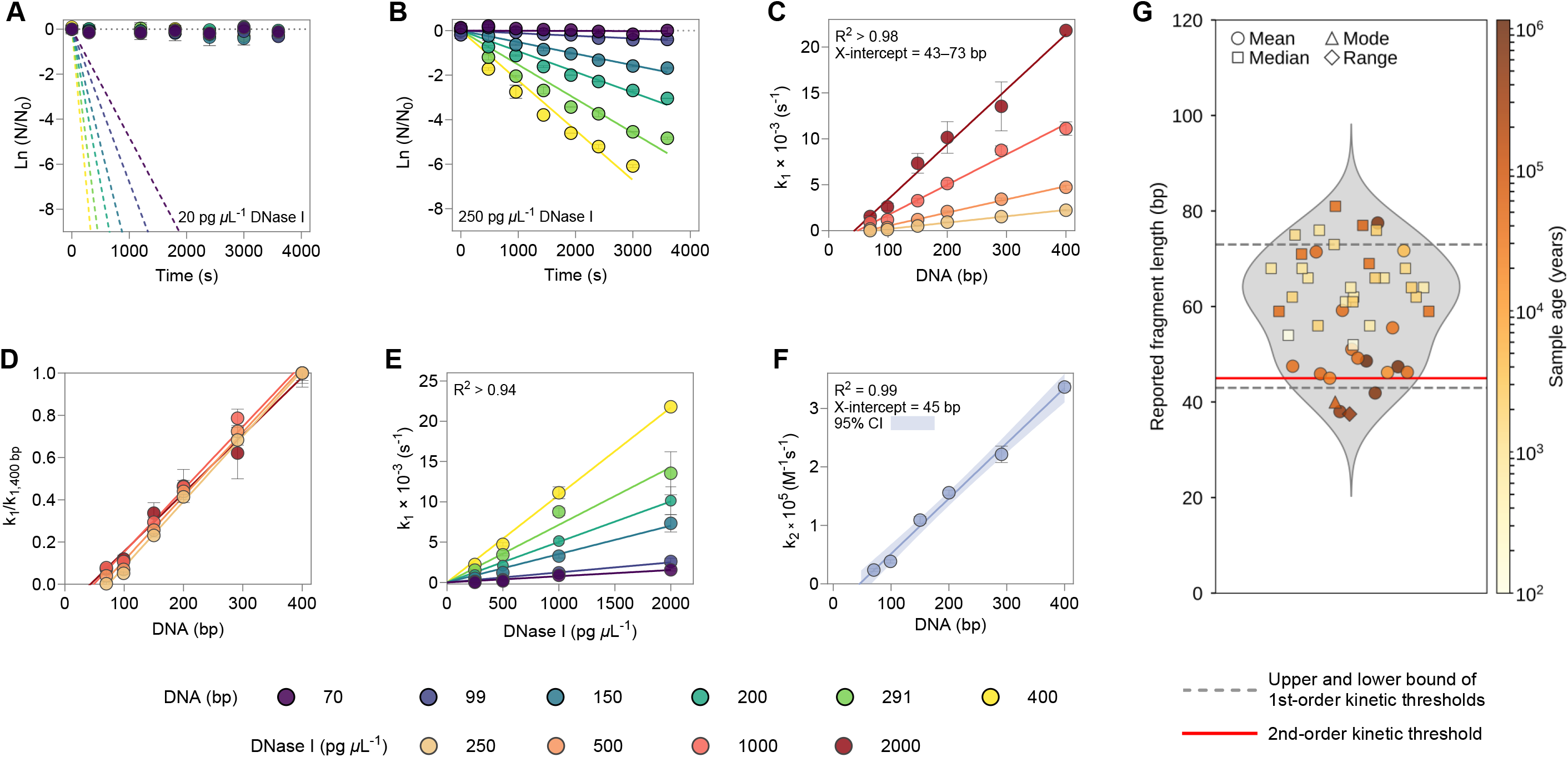
Selective preservation of ultrashort DNA fragments at hydroxyapatite surfaces. **(A)** DNA adsorbed to hydroxyapatite shows no observable degradation at 20 pg µL⁻¹ DNase I, whereas the modeled decay in the absence of minerals (dashed lines) predicts extensive fragmentation, highlighting suppression of DNase I activity. **(B)** At low DNase I loadings, hydrolysis of adsorbed DNA follows pseudo-first-order kinetics. **(C)** The pseudo-first-order rate constants (k_1,ads_) increase linearly with fragment length with a positive x-intercept of 43–73 bp. **(D)** k_1,ads_ normalized to the 400 bp rates follow similar trends across all DNase I loadings. **(E)** k_1,ads_ scales linearly with DNase I concentration. **(F)** The second-order rate constants (k_2,ads_) show a similar dependence on fragment length, with an intercept of ∼45 bp. Unlike aqueous-phase hydrolysis, where rates scale from the origin, the positive x-intercepts of k_1,ads_ and k_2,ads_ indicate markedly reduced degradation of adsorbed fragments below this threshold, preferentially preserving ultrashort DNA fragments. **(G)** Fragment lengths (mean, median, mode or range midpoint) of bone-derived aDNA (table S4) align well with the kinetic thresholds obtained in this study. Solid lines represent linear regressions (A to F). All experiments were performed in duplicate (n = 2). Symbols represent the mean, and error bars indicate the measurement range for (A and B) and the standard error of fitted rate constants (C to F).

Critically, beyond the overall reduction of DNA degradation rates (*26*, *27*, *34*), we observe enhanced protection of ultrashort DNA fragments at mineral surfaces. At 250 pg *µ*L⁻¹ DNase I, adsorbed DNA followed pseudo-first-order kinetics, with degradation rates increasing with fragment length (Fig. 2B). The 400 bp fragments were extensively hydrolyzed, while 70 and 99 bp fragments remained largely intact. If degradation scaled linearly with fragment length, assuming equal accessibility of each phosphodiester bond to DNase I, the 70 and 99 bp fragments would be expected to undergo 76 ± 2% and 86 ± 1% degradation, respectively, after 1 h, based on the observed degradation of the 400 bp fragments. Instead, only 2 ± 7% and 34 ± 4% degradation was observed, respectively. Thus, adsorption suppresses hydrolysis disproportionately as fragment length decreases, with the strongest protection occurring for ultrashort fragments.

The same deviation in fragment-length dependence was also evident in the rate constants. The pseudo-first-order rate constants at the surface (k_1,ads_) decreased linearly with decreasing fragment length (R² > 0.98) across all enzyme loadings but, interestingly, did not extrapolate through the origin and instead resulted in x-intercepts of 43–73 bp, with all 95% CIs above 0 bp (Fig. 2C, fig. S9). The slight decline of the intercepts with increasing DNase I loading indicates that hydrolysis of the shortest fragments is slowed rather than halted (fig. S9). The second-order rate constants at the surface (k_2,ads_) followed the same pattern, extrapolating to ∼45 bp (95% CI, 21–65 bp, R² > 0.99; Fig. 2F), revealing a fragment-length threshold below which hydrolysis is strongly suppressed. The normalized k_1,ads_/k_1,400 bp,ads_ values followed similar trends across DNase I concentrations (Fig. 2D). These relationships provide a generalized second-order rate law for enzymatic hydrolysis incorporating the fragment-length threshold (Eq. 3, 4) for DNA adsorbed onto hydroxyapatite surfaces.

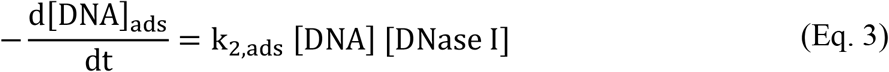

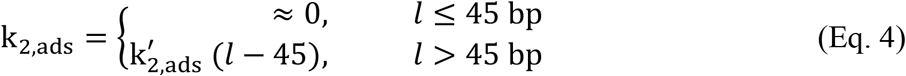

Eq. 4 has the same form as the aqueous rate law (Eq. 2) but applied only to the portion of each fragment exceeding ∼45 bp, implying fragments shorter than this threshold are largely protected. The per-base-pair hydrolysis rate constant in the presence of hydroxyapatite (k^′^_2,ads_ = (0.95 ± 0.04) × 10^3^ M^−1^ s^−1^ bp^−1^) is ∼100-fold smaller than the corresponding aqueous-phase value (k^′^_2,aq_ = (1.06 ± 0.01) × 10^5^ M^−1^ s^−1^ bp^−1^), highlighting the suppression of nuclease-mediated degradation at the mineral surface. More importantly, the positive length intercepts of k_1,ads_ and k_2,ads_, and the near-complete preservation of 70 bp DNA at low DNase I loadings indicate that this protection does not simply arise from a uniform reduction in hydrolysis rates. Instead, adsorption to hydroxyapatite imposes a kinetic threshold below which ultrashort DNA enters a distinct protective regime, departing fundamentally from the stochastic length-dependent scaling expected from aqueous-phase degradation.

To assess whether these kinetic thresholds are also reflected in preserved skeletal aDNA, we compared them with typical fragment lengths (median, mean, mode or range midpoint, as reported) from a literature-derived dataset (*10*), supplemented by seven additional studies, including successive records for the oldest skeletal DNA, together spanning ∼100 to ∼1.2 million years in age (Fig. 2G and table S4). Typical fragment lengths in this time frame ranged from ∼38 to 81 bp, with no systematic dependence on sample age or location (*10*). Because extraction and library preparation preferentially lose fragments shorter than ∼35 bp (*13*, *35*), reported typical aDNA lengths are likely upper estimates. Even so, they remain below 100 bp and align well with our kinetic thresholds (43–73 bp and ∼45 bp). Recovering the missing ultrashort fragments would shift typical lengths closer to or below these thresholds, consistent with length-selective protection. The absence of an age-dependent decline in typical fragment length, together with the persistent dominance of fragments shorter than 100 bp, argues against length-independent random fragmentation and is instead consistent with a kinetic threshold, suggesting that mineral association may be a key determinant of the selective persistence of ultrashort fragments.

### Plausible mechanisms

We suggest that DNA protection at mineral surfaces arises from two complementary mechanisms: attenuated activity of surface-bound nucleases and length-dependent conformational constraints on adsorbed DNA, which cooperatively hinder the formation of productive enzyme–substrate complexes and subsequent hydrolysis. The first mechanism, nuclease adsorption to mineral surfaces attenuating catalytic activity (*30*), has long been implicated in the preservation of extracellular DNA in sediments and soils (*36*). Nucleases can bind strongly to mineral surfaces through electrostatic interactions and coordination with surface functional groups (*37*). At pH 7, DNase I (isoelectric point 4.8–5.2) (*38*) carries a net negative charge, whereas hydroxyapatite (point of zero charge ∼7.6) (*39*) is expected to be slightly positively charged, favoring electrostatic adsorption. Consistent with this, >94% of DNase I remained surface-bound during the hydrolysis experiments (fig. S10). This attenuation can arise in three ways: conformational distortion that compromises catalytic function; immobilization that constrains access to substrate despite retaining intrinsic activity; and unfavorable binding orientations that position the active site towards the mineral surface, rendering it inaccessible to DNA. Collectively, they provide a basis for the reduced degradation rates observed across all fragment lengths, but cannot alone explain the selective preservation of ultrashort fragments.

The second mechanism, length-dependent differences in DNA adsorption architecture, may account for this selectivity. DNA below its persistence length, the characteristic length below which DNA behaves as a stiff rod, likely adsorbs flat, allowing multipoint attachment to the mineral surface, whereas longer fragments can increasingly bend to adopt a loop–train–tail architecture (*40*, *41*), as illustrated in Fig. 3B. The persistence length of aqueous-phase DNA is ∼50 nm (∼150 bp) (*42*), but adsorption to a positively charged surface reduces it by screening electrostatic repulsion along the phosphate backbone (*43*). Although the persistence length of DNA adsorbed on hydroxyapatite has not been measured owing to its heterogeneous surface topography, measurements on other positively charged surfaces report reduced effective persistence length as low as ∼11 nm (∼32 bp) on polyamine-coated mica (*43*) and ∼ 24–26 nm (∼71–76 bp) on charged carbon and polylysine films (*44*).

**Fig. 3.**
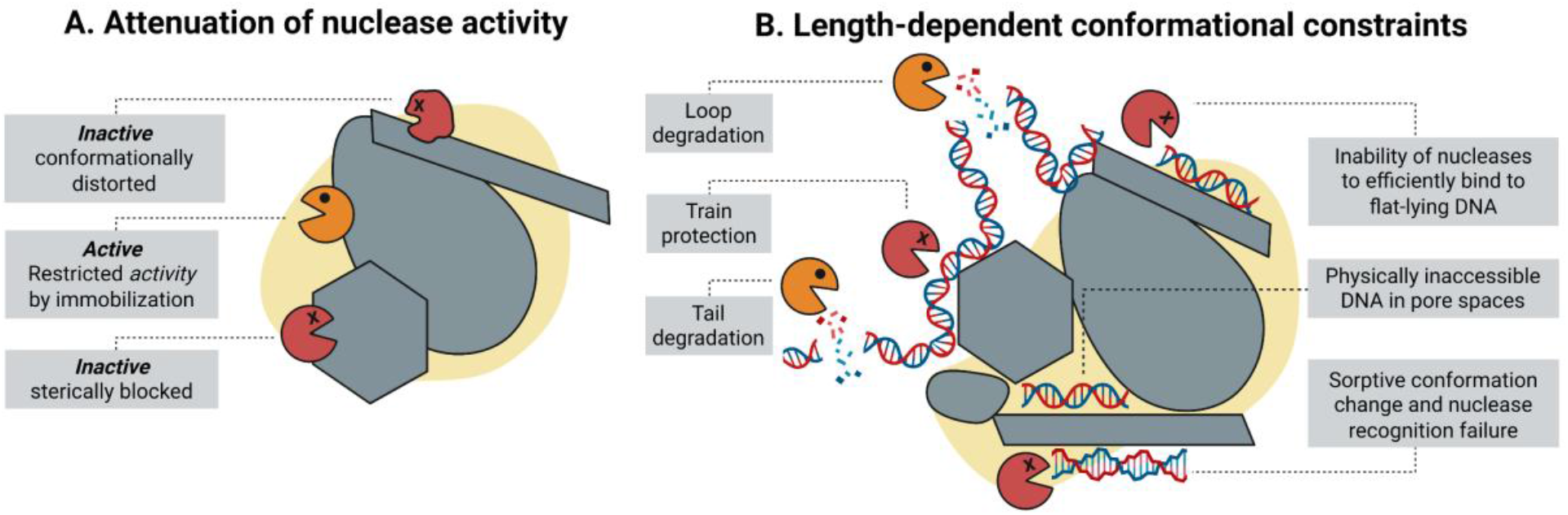
Plausible mechanisms for enhanced protection of ultrashort DNA fragments at hydroxyapatite surfaces. Protection of DNA adsorbed at mineral surfaces may arise from multiple synergistic mechanisms. Adsorption of nucleases to minerals restricts or inactivates enzymatic activity, thereby conferring protection to surface-bound DNA **(A)**. However, the selective preservation of ultrashort DNA arises not solely from nuclease inactivation, but from the combined effects of DNA–mineral interactions and the architecture of adsorbed fragments **(B)**. Loops and tails extending away from the surface remain accessible to nucleases, whereas short, flat-lying DNA segments—especially those below the persistence length—are sterically shielded and poorly suited for efficient substrate binding. Adsorption-induced conformational changes may further inhibit substrate binding, although such effects are likely limited to fragments in the vicinity of the mineral surface, i.e., flat-lying ultrashort fragments. Finally, incorporation of ultrashort fragments into porous mineral aggregates may render them physically inaccessible to nucleases, further contributing to their long-term stability.

We propose that these length-dependent adsorption architectures differ in nuclease accessibility. Loops and tails extending away from the surface remain accessible to nucleases, whereas flat-lying train segments may be protected in three non-mutually-exclusive ways. First, adsorption may impose steric constraints, hindering nuclease binding. Second, adsorption can induce transitions from the native B-form to A- or Z-like conformations, as reported for clays (*30*) and iron oxides (*45*), impairing nuclease substrate recognition. Third, even when the native DNA conformation is retained, DNase I catalysis requires minor-groove widening and helix bending (*32*), deformations that tightly adsorbed train segments may be unable to undergo, so that DNase I may bind without cleaving, consistent with its repeated but unproductive association with conformationally constrained DNA (*46*).

Because ultrashort fragments below the persistence length likely adsorb as a single train, they are largely shielded along their entire length, whereas cleavage within the loops and tails of longer fragments would progressively shorten them toward train-sized, ultrashort products. Consistent with this model, the interfacial persistence length range (∼32–76 bp) overlaps closely with our observed kinetic thresholds and typical fragment lengths of ancient bone DNA (Fig. 2), supporting the hypothesis that adsorption-induced conformational constraints drive selective preservation of ultrashort DNA fragments.

### Implications for aDNA preservation in bones and sediments

Our results show that adsorption to the bone mineral hydroxyapatite alters the scaling of enzymatic degradation rates with fragment length, favoring the persistence of ultrashort DNA—indicating that its prevalence in aDNA archives arises not merely from progressive fragmentation, but also from a length-selective kinetic constraint imposed by bone mineral.

The kinetic threshold identified here represents a fragment length below which the degradation rate of adsorbed DNA decreases disproportionately, rather than an absolute limit to degradation. Once rapid post-mortem fragmentation by endogenous nucleases reduces fragments towards this threshold (*11*), abiotic pathways may increasingly contribute to sub-threshold degradation, although their fragment-length dependence at mineral surfaces remains unknown. DNA degradation therefore likely continues over extended timescales, consistent with the progressive loss of most endogenous DNA from ancient remains rather than its indefinite preservation as ultrashort fragments (*16*, *34*).

The physicochemical properties of skeletal tissue likely further modulate the rate of this long-term degradation. Higher mineral content may enhance adsorptive protection, while low porosity may restrict nuclease access (*22*; Fig. 3B), potentially explaining the high aDNA recovery from petrous bone and dental cementum (*47*, *48*). Bone collagen content has also been associated with aDNA yield, although this relationship may not be causal, as conditions that promote collagen degradation may simultaneously promote DNA degradation (*49*). These skeletal properties vary among tissues within an individual and across taxa, and their effects are, in turn, shaped by burial conditions, including temperature, humidity, and pH. While our findings provide a mechanistic basis for fragment-length-dependent preservation on a model bone mineral, how diverse skeletal tissues and burial conditions modulate the kinetic threshold remains an important question for future research.

The implications of these findings may extend beyond skeletal remains. Because the protection arises from DNA–mineral interactions rather than from bone itself, similar length-selective protection may operate on sedimentary minerals such as iron oxides and clays, which strongly adsorb DNA (*29*). This possibility is consistent with the dominance of ultrashort fragments in sediments (*50*), where mineral-bound aDNA has been recovered from deposits up to ∼2 million years old (*51*), exceeding the oldest skeletal aDNA (∼1.2 million years) (*2*). Because adsorption properties differ among minerals, we predict that the preservation threshold, and thus the length distribution of surviving DNA, will vary with archive mineralogy. Determining whether different environmental minerals exhibit similar length-dependent kinetic transitions will establish the generality of adsorption-driven protection. These findings may also guide recovery strategies: methods targeting mineral-bound ultrashort DNA fractions (below ∼45 bp in bone, and potentially at mineral-specific thresholds in sediments) could improve recovery of endogenous DNA from the oldest specimens. More broadly, our findings position mineral surfaces not as passive repositories of ancient genetic material, but as length-selective filters that govern which fragments of genetic information persist over geological timescales.

## Acknowledgments

We thank T. Böttcher for providing access to the LightCycler 96 qPCR instrument in his laboratory, J. Neubauer and S. Joge for support with qPCR, C. E. Morriss for TEM imaging, A. J. Brijit and J. Wu for fruitful discussions and H. Lenitz for general laboratory support.

## Funding

This study was supported by a grant from the University of Vienna Research Platform MINERVA (https://minerva.univie.ac.at) and by research project I5761-N of the Austrian FWF.

## Author contributions

V.V.S., N.K., R.L.K. and S.M.K. conceived and designed the study. V.V.S. developed the methods, performed the experiments, analyzed and visualized the data and wrote the first draft of the manuscript. F.E. performed preliminary DNA hydrolysis experiments. N.K., R.L.K. and S.M.K. supervised the research. N.K., R.P. and S.M.K. acquired the funding. All authors discussed the results and commented on the manuscript.

## Competing interests

The authors declare that they have no competing interests.

## Data, code, and materials availability

All data are available in the main text or the supplementary materials.

## Supplementary Materials

Materials and Methods

Figs. S1 to S10

Tables S1 to S4

References (*52–60*)

## Notes

### Competing Interest Statement

The authors have declared no competing interest.

## References and notes

1. L. Orlando, A. Ginolhac, G. Zhang, D. Froese, A. Albrechtsen, M. Stiller, M. Schubert, E. Cappellini, B. Petersen, I. Moltke, P. L. F. Johnson, M. Fumagalli, J. T. Vilstrup, M. Raghavan, T. Korneliussen, A.-S. Malaspinas, J. Vogt, D. Szklarczyk, C. D. Kelstrup, J. Vinther, A. Dolocan, J. Stenderup, A. M. V. Velazquez, J. Cahill, M. Rasmussen, X. Wang, J. Min, G. D. Zazula, A. Seguin-Orlando, C. Mortensen, K. Magnussen, J. F. Thompson, J. Weinstock, K. Gregersen, K. H. Røed, V. Eisenmann, C. J. Rubin, D. C. Miller, D. F. Antczak, M. F. Bertelsen, S. Brunak, K. A. S. Al-Rasheid, O. Ryder, L. Andersson, J. Mundy, A. Krogh, M. T. P. Gilbert, K. Kjær, T. Sicheritz-Ponten, L. J. Jensen, J. V. Olsen, M. Hofreiter, R. Nielsen, B. Shapiro, J. Wang, E. Willerslev, Recalibrating Equus Evolution Using the Genome Sequence of an Early Middle Pleistocene Horse. Nature 499, 74–78 (2013).

2. T. van der Valk, P. Pečnerová, D. Díez-del-Molino, A. Bergström, J. Oppenheimer, S. Hartmann, G. Xenikoudakis, J. A. Thomas, M. Dehasque, E. Sağlıcan, F. R. Fidan, I. Barnes, S. Liu, M. Somel, P. D. Heintzman, P. Nikolskiy, B. Shapiro, P. Skoglund, M. Hofreiter, A. M. Lister, A. Götherström, L. Dalén, Million-year-old DNA sheds light on the genomic history of mammoths. Nature 591, 265–269 (2021).

3. M. Meyer, J.-L. Arsuaga, C. de Filippo, S. Nagel, A. Aximu-Petri, B. Nickel, I. Martínez, A. Gracia, J. M. B. de Castro, E. Carbonell, B. Viola, J. Kelso, K. Prüfer, S. Pääbo, Nuclear DNA sequences from the Middle Pleistocene Sima de los Huesos hominins. Nature 531, 504–507 (2016).

4. A. Akbari, A. Perry, A. R. Barton, M. Kariminejad, S. Gazal, Z. Li, Y. Zeng, A. Mittnik, N. Patterson, M. Mah, X. Zhou, A. L. Price, E. S. Lander, R. Pinhasi, N. Rohland, S. Mallick, D. Reich, Ancient DNA reveals pervasive directional selection across West Eurasia. Nature 654, 419–428 (2026).

5. E. D. Lorenzen, D. Nogués-Bravo, L. Orlando, J. Weinstock, J. Binladen, K. A. Marske, A. Ugan, M. K. Borregaard, M. T. P. Gilbert, R. Nielsen, S. Y. W. Ho, T. Goebel, K. E. Graf, D. Byers, J. T. Stenderup, M. Rasmussen, P. F. Campos, J. A. Leonard, K.-P. Koepfli, D. Froese, G. Zazula, T. W. Stafford, K. Aaris-Sørensen, P. Batra, A. M. Haywood, J. S. Singarayer, P. J. Valdes, G. Boeskorov, J. A. Burns, S. P. Davydov, J. Haile, D. L. Jenkins, P. Kosintsev, T. Kuznetsova, X. Lai, L. D. Martin, H. G. McDonald, D. Mol, M. Meldgaard, K. Munch, E. Stephan, M. Sablin, R. S. Sommer, T. Sipko, E. Scott, M. A. Suchard, A. Tikhonov, R. Willerslev, R. K. Wayne, A. Cooper, M. Hofreiter, A. Sher, B. Shapiro, C. Rahbek, E. Willerslev, Species-specific responses of Late Quaternary megafauna to climate and humans. Nature 479, 359–364 (2011).

6. W. Haak, I. Lazaridis, N. Patterson, N. Rohland, S. Mallick, B. Llamas, G. Brandt, S. Nordenfelt, E. Harney, K. Stewardson, Q. Fu, A. Mittnik, E. Bánffy, C. Economou, M. Francken, S. Friederich, R. G. Pena, F. Hallgren, V. Khartanovich, A. Khokhlov, M. Kunst, P. Kuznetsov, H. Meller, O. Mochalov, V. Moiseyev, N. Nicklisch, S. L. Pichler, R. Risch, M. A. Rojo Guerra, C. Roth, A. Szécsényi-Nagy, J. Wahl, M. Meyer, J. Krause, D. Brown, D. Anthony, A. Cooper, K. W. Alt, D. Reich, Massive migration from the steppe was a source for Indo-European languages in Europe. Nature 522, 207–211 (2015).

7. J. Soubrier, G. Gower, K. Chen, S. M. Richards, B. Llamas, K. J. Mitchell, S. Y. W. Ho, P. Kosintsev, M. S. Y. Lee, G. Baryshnikov, R. Bollongino, P. Bover, J. Burger, D. Chivall, E. Crégut-Bonnoure, J. E. Decker, V. B. Doronichev, K. Douka, D. A. Fordham, F. Fontana, C. Fritz, J. Glimmerveen, L. V. Golovanova, C. Groves, A. Guerreschi, W. Haak, T. Higham, E. Hofman-Kamińska, A. Immel, M.-A. Julien, J. Krause, O. Krotova, F. Langbein, G. Larson, A. Rohrlach, A. Scheu, R. D. Schnabel, J. F. Taylor, M. Tokarska, G. Tosello, J. van der Plicht, A. van Loenen, J.-D. Vigne, O. Wooley, L. Orlando, R. Kowalczyk, B. Shapiro, A. Cooper, Early cave art and ancient DNA record the origin of European bison. Nat. Commun. 7, 13158 (2016).

8. J. L. Boore, Animal mitochondrial genomes. Nucleic Acids Res. 27, 1767–1780 (1999).

9. A. Rhie, S. A. McCarthy, O. Fedrigo, J. Damas, G. Formenti, S. Koren, M. Uliano-Silva, W. Chow, A. Fungtammasan, J. Kim, C. Lee, B. J. Ko, M. Chaisson, G. L. Gedman, L. J. Cantin, F. Thibaud-Nissen, L. Haggerty, I. Bista, M. Smith, B. Haase, J. Mountcastle, S. Winkler, S. Paez, J. Howard, S. C. Vernes, T. M. Lama, F. Grutzner, W. C. Warren, C. N. Balakrishnan, D. Burt, J. M. George, M. T. Biegler, D. Iorns, A. Digby, D. Eason, B. Robertson, T. Edwards, M. Wilkinson, G. Turner, A. Meyer, A. F. Kautt, P. Franchini, H. W. Detrich, H. Svardal, M. Wagner, G. J. P. Naylor, M. Pippel, M. Malinsky, M. Mooney, M. Simbirsky, B. T. Hannigan, T. Pesout, M. Houck, A. Misuraca, S. B. Kingan, R. Hall, Z. Kronenberg, I. Sović, C. Dunn, Z. Ning, A. Hastie, J. Lee, S. Selvaraj, R. E. Green, N. H. Putnam, I. Gut, J. Ghurye, E. Garrison, Y. Sims, J. Collins, S. Pelan, J. Torrance, A. Tracey, J. Wood, R. E. Dagnew, D. Guan, S. E. London, D. F. Clayton, C. V. Mello, S. R. Friedrich, P. V. Lovell, E. Osipova, F. O. Al-Ajli, S. Secomandi, H. Kim, C. Theofanopoulou, M. Hiller, Y. Zhou, R. S. Harris, K. D. Makova, P. Medvedev, J. Hoffman, P. Masterson, K. Clark, F. Martin, K. Howe, P. Flicek, B. P. Walenz, W. Kwak, H. Clawson, M. Diekhans, L. Nassar, B. Paten, R. H. S. Kraus, A. J. Crawford, M. T. P. Gilbert, G. Zhang, B. Venkatesh, R. W. Murphy, K.-P. Koepfli, B. Shapiro, W. E. Johnson, F. Di Palma, T. Marques-Bonet, E. C. Teeling, T. Warnow, J. M. Graves, O. A. Ryder, D. Haussler, S. J. O’Brien, J. Korlach, H. A. Lewin, K. Howe, E. W. Myers, R. Durbin, A. M. Phillippy, E. D. Jarvis, Towards complete and error-free genome assemblies of all vertebrate species. Nature 592, 737–746 (2021).

10. S. Sawyer, J. Krause, K. Guschanski, V. Savolainen, S. Pääbo, Temporal Patterns of Nucleotide Misincorporations and DNA Fragmentation in Ancient DNA. PLOS ONE 7, e34131 (2012).

11. J. Dabney, M. Meyer, S. Pääbo, Ancient DNA Damage. Cold Spring Harb. Perspect. Biol. 5, a012567 (2013).

12. T. Lindahl, Instability and decay of the primary structure of DNA. Nature 362, 709–715 (1993).

13. I. Glocke, M. Meyer, Extending the spectrum of DNA sequences retrieved from ancient bones and teeth. Genome Res. 27, 1230–1237 (2017).

14. J. Dabney, M. Knapp, I. Glocke, M.-T. Gansauge, A. Weihmann, B. Nickel, C. Valdiosera, N. García, S. Pääbo, J.-L. Arsuaga, M. Meyer, Complete mitochondrial genome sequence of a Middle Pleistocene cave bear reconstructed from ultrashort DNA fragments. Proc. Natl. Acad. Sci. U.S.A. **110**, 15758–15763 (2013).

15. S. Vai, S. Sarno, M. Lari, D. Luiselli, G. Manzi, M. Gallinaro, S. Mataich, A. Hübner, A. Modi, E. Pilli, M. A. Tafuri, D. Caramelli, S. di Lernia, Ancestral mitochondrial N lineage from the Neolithic ‘green’ Sahara. Sci. Rep. 9, 3530 (2019).

16. L. Kistler, R. Ware, O. Smith, M. Collins, R. G. Allaby, A new model for ancient DNA decay based on paleogenomic meta-analysis. Nucleic Acids Res. 45, 6310–6320 (2017).

17. T. Lindahl, B. Nyberg, Rate of depurination of native deoxyribonucleic acid. Biochemistry 11, 3610–3618 (1972).

18. E. Ballmer, K. McNeill, K. Deiner, Potential Role of Photochemistry in Environmental DNA Degradation. Environ. Sci. Technol. Lett. 11, 1284–1295 (2024).

19. M. W. Pedersen, S. Overballe-Petersen, L. Ermini, C. D. Sarkissian, J. Haile, M. Hellstrom, J. Spens, P. F. Thomsen, K. Bohmann, E. Cappellini, I. B. Schnell, N. A. Wales, C. Carøe, P. F. Campos, A. M. Z. Schmidt, M. T. P. Gilbert, A. J. Hansen, L. Orlando, E. Willerslev, Ancient and modern environmental DNA. Philos. Trans. R. Soc. B Biol. Sci. 370, 20130383 (2015).

20. K. M. Nielsen, P. J. Johnsen, D. Bensasson, D. Daffonchio, Release and persistence of extracellular DNA in the environment. Environ. Biosafety Res. 6, 37–53 (2007).

21. P. F. Campos, O. E. Craig, G. Turner-Walker, E. Peacock, E. Willerslev, M. T. P. Gilbert, DNA in ancient bone – Where is it located and how should we extract it? Ann. Anat. - Anat. Anz. 194, 7–16 (2012).

22. M. Salamon, N. Tuross, B. Arensburg, S. Weiner, Relatively well preserved DNA is present in the crystal aggregates of fossil bones. Proc. Natl. Acad. Sci. U.S.A. 102, 13783–13788 (2005).

23. A. Götherström, M. J. Collins, A. Angerbjörn, K. Lidén, Bone preservation and DNA amplification. Archaeometry 44, 395–404 (2002).

24. A. Grunenwald, C. Keyser, A. M. Sautereau, E. Crubézy, B. Ludes, C. Drouet, Adsorption of DNA on biomimetic apatites: Toward the understanding of the role of bone and tooth mineral on the preservation of ancient DNA. Appl. Surf. Sci. 292, 867–875 (2014).

25. W.-Y. Chen, M.-S. Lin, P.-H. Lin, P.-S. Tasi, Y. Chang, S. Yamamoto, Studies of the interaction mechanism between single strand and double-strand DNA with hydroxyapatite by microcalorimetry and isotherm measurements. Colloids Surf. A Physicochem Eng. Asp. 295, 274–283 (2007).

26. M. Brundin, D. Figdor, G. Sundqvist, U. Sjögren, DNA Binding to Hydroxyapatite: A Potential Mechanism for Preservation of Microbial DNA. J. Endod. 39, 211–216 (2013).

27. L. J. Del Valle, O. Bertran, G. Chaves, G. Revilla-López, M. Rivas, M. T. Casas, J. Casanovas, P. Turon, J. Puiggalí, C. Alemán, DNA adsorbed on hydroxyapatite surfaces. J. Mater. Chem. B 2, 6953–6966 (2014).

28. G. Zuo, Y. Wan, X. Meng, Q. Zhao, K. Ren, S. Jia, J. Wang, Synthesis and characterization of a lamellar hydroxyapatite/DNA nanohybrid. Mater. Chem. Phys. 126, 470–475 (2011).

29. V. V. Singh, N. Kumar, R. L. Kimber, Á. Weiser, R. Pinhasi, S. M. Kraemer, Polymer Length Governs DNA Adsorption Dynamics on Mineral Surfaces. Environ. Sci. Technol. 59, 20462–20473 (2025).

30. P. Cai, Q.-Y. Huang, X.-W. Zhang, Interactions of DNA with Clay Minerals and Soil Colloidal Particles and Protection against Degradation by DNase. Environ. Sci. Technol. 40, 2971–2976 (2006).

31. G. Mikutis, L. Schmid, W. J. Stark, R. N. Grass, Length-dependent DNA degradation kinetic model: Decay compensation in DNA tracer concentration measurements. AIChE J. 65, 40–48 (2019).

32. A. Lahm, D. Suck, DNase I-induced DNA conformation: 2 Å Structure of a DNase I-octamer complex. J. Mol. Biol. 222, 645–667 (1991).

33. K. J. Breslauer, R. Frank, H. Blöcker, L. A. Marky, Predicting DNA duplex stability from the base sequence. Proc. Natl. Acad. Sci. U.S.A. 83, 3746–3750 (1986).

34. M. E. Allentoft, M. Collins, D. Harker, J. Haile, C. L. Oskam, M. L. Hale, P. F. Campos, J. A. Samaniego, M. T. P. Gilbert, E. Willerslev, G. Zhang, R. P. Scofield, R. N. Holdaway, M. Bunce, The half-life of DNA in bone: measuring decay kinetics in 158 dated fossils. Proc. R. Soc. B Biol. Sci. 279, 4724–4733 (2012).

35. N. Rohland, I. Glocke, A. Aximu-Petri, M. Meyer, Extraction of highly degraded DNA from ancient bones, teeth and sediments for high-throughput sequencing. Nat. Protoc. 13, 2447–2461 (2018).

36. M. G. Lorenz, W. Wackernagel, Adsorption of DNA to sand and variable degradation rates of adsorbed DNA. Appl. Environ. Microbiol. 53, 2948–2952 (1987).

37. W. H. Yu, N. Li, D. S. Tong, C. H. Zhou, C. X. Lin, C. Y. Xu, Adsorption of proteins and nucleic acids on clay minerals and their interactions: A review. Appl. Clay Sci. 80–81, 443–452 (2013).

38. H. S. Kim, T.-H. Liao, Isoelectric focusing of multiple forms of DNase in thin layers of polyacrylamide gel and detection of enzymatic activity with a zymogram method following separation. Anal. Biochem. 119, 96–101 (1982).

39. L. C. Bell, A. M. Posner, J. P. Quirk, Surface Charge Characteristics of Hydroxyapatite and Fluorapatite. Nature 239, 515–517 (1972).

40. F. T. Hesselink, On the theory of polyelectrolyte adsorption: The effect on adsorption behavior of the electrostatic contribution to the adsorption free energy. J. Colloid Interface Sci. 60, 448–466 (1977).

41. S. V. Kraevsky, N. A. Barinov, O. V. Morozova, V. V. Palyulin, A. V. Kremleva, D. V. Klinov, Features of DNA–Montmorillonite Binding Visualized by Atomic Force Microscopy. Int. J. Mol. Sci. 24, 9827 (2023).

42. Y. Lu, B. Weers, N. C. Stellwagen, DNA persistence length revisited. Biopolymers 61, 261–275 (2002).

43. A. Podestà, M. Indrieri, D. Brogioli, G. S. Manning, P. Milani, R. Guerra, L. Finzi, D. Dunlap, Positively Charged Surfaces Increase the Flexibility of DNA. Biophys. J. 89, 2558–2563 (2005).

44. F. G. A. Faas, B. Rieger, L. J. van Vliet, D. I. Cherny, DNA Deformations near Charged Surfaces: Electron and Atomic Force Microscopy Views. Biophys. J. 97, 1148–1157 (2009).

45. E. Hettiarachchi, V. H. Grassian, Impact of Surface Adsorption on DNA Structure and Stability: Implications for Environmental DNA Interactions with Iron Oxide Surfaces. Langmuir 40, 27194–27205 (2024).

46. J. Yang, Y. Qiu, K. Lim, T. Ando, R. W. Wong, Shield strike shatter in DNA topology and nuclease interactions. Nat. Commun. 17, 9876 (2026).

47. H. B. Hansen, P. B. Damgaard, A. Margaryan, J. Stenderup, N. Lynnerup, E. Willerslev, M. E. Allentoft, Comparing Ancient DNA Preservation in Petrous Bone and Tooth Cementum. PLOS ONE 12, e0170940 (2017).

48. R. Pinhasi, D. Fernandes, K. Sirak, M. Novak, S. Connell, S. Alpaslan-Roodenberg, F. Gerritsen, V. Moiseyev, A. Gromov, P. Raczky, A. Anders, M. Pietrusewsky, G. Rollefson, M. Jovanovic, H. Trinhhoang, G. Bar-Oz, M. Oxenham, H. Matsumura, M. Hofreiter, Optimal Ancient DNA Yields from the Inner Ear Part of the Human Petrous Bone. PLOS ONE 10, e0129102 (2015).

49. I. Kontopoulos, K. Penkman, V. E. Mullin, L. Winkelbach, M. Unterländer, A. Scheu, S. Kreutzer, H. B. Hansen, A. Margaryan, M. D. Teasdale, B. Gehlen, M. Street, N. Lynnerup, I. Liritzis, A. Sampson, C. Papageorgopoulou, M. E. Allentoft, J. Burger, D. G. Bradley, M. J. Collins, Screening archaeological bone for palaeogenetic and palaeoproteomic studies. PLOS ONE 15, e0235146 (2020).

50. U. Herzschuh, J. F. Weiß, K. R. Stoof-Leichsenring, L. Harms, D. Nürnberg, J. Müller, Dynamic land-plant carbon sources in marine sediments inferred from ancient DNA. Commun. Earth Environ. 6, 78 (2025).

51. K. H. Kjær, M. Winther Pedersen, B. De Sanctis, B. De Cahsan, T. S. Korneliussen, C. S. Michelsen, K. K. Sand, S. Jelavić, A. H. Ruter, A. M. A. Schmidt, K. K. Kjeldsen, A. S. Tesakov, I. Snowball, J. C. Gosse, I. G. Alsos, Y. Wang, C. Dockter, M. Rasmussen, M. E. Jørgensen, B. Skadhauge, A. Prohaska, J. Å. Kristensen, M. Bjerager, M. E. Allentoft, E. Coissac, A. Rouillard, A. Simakova, A. Fernandez-Guerra, C. Bowler, M. Macias-Fauria, L. Vinner, J. J. Welch, A. J. Hidy, M. Sikora, M. J. Collins, R. Durbin, N. K. Larsen, E. Willerslev, A 2-million-year-old ecosystem in Greenland uncovered by environmental DNA. Nature 612, 283–291 (2022).

52. Y. Li, Y. Wang, Y. Li, W. Luo, J. Jiang, J. Zhao, C. Liu, Controllable Synthesis of Biomimetic Hydroxyapatite Nanorods with High Osteogenic Bioactivity. ACS Biomater. Sci. Eng. 6, 320–328 (2020).

53. J. M. Lim, R. Tevatia, R. F. Saraf, Quantitative PCR of Small Nucleic Acids: Size Matters. ChemistrySelect 6, 2975–2979 (2021).

54. M. Meyer, Q. Fu, A. Aximu-Petri, I. Glocke, B. Nickel, J.-L. Arsuaga, I. Martínez, A. Gracia, J. M. B. de Castro, E. Carbonell, S. Pääbo, A mitochondrial genome sequence of a hominin from Sima de los Huesos. Nature 505, 403–406 (2014).

55. M. Meyer, M. Kircher, M.-T. Gansauge, H. Li, F. Racimo, S. Mallick, J. G. Schraiber, F. Jay, K. Prüfer, C. de Filippo, P. H. Sudmant, C. Alkan, Q. Fu, R. Do, N. Rohland, A. Tandon, M. Siebauer, R. E. Green, K. Bryc, A. W. Briggs, U. Stenzel, J. Dabney, J. Shendure, J. Kitzman, M. F. Hammer, M. V. Shunkov, A. P. Derevianko, N. Patterson, A. M. Andrés, E. E. Eichler, M. Slatkin, D. Reich, J. Kelso, S. Pääbo, A High-Coverage Genome Sequence from an Archaic Denisovan Individual. Science 338, 222–226 (2012).

56. K. Prüfer, F. Racimo, N. Patterson, F. Jay, S. Sankararaman, S. Sawyer, A. Heinze, G. Renaud, P. H. Sudmant, C. de Filippo, H. Li, S. Mallick, M. Dannemann, Q. Fu, M. Kircher, M. Kuhlwilm, M. Lachmann, M. Meyer, M. Ongyerth, M. Siebauer, C. Theunert, A. Tandon, P. Moorjani, J. Pickrell, J. C. Mullikin, S. H. Vohr, R. E. Green, I. Hellmann, P. L. F. Johnson, H. Blanche, H. Cann, J. O. Kitzman, J. Shendure, E. E. Eichler, E. S. Lein, T. E. Bakken, L. V. Golovanova, V. B. Doronichev, M. V. Shunkov, A. P. Derevianko, B. Viola, M. Slatkin, D. Reich, J. Kelso, S. Pääbo, The complete genome sequence of a Neanderthal from the Altai Mountains. Nature 505, 43–49 (2014).

57. M. Hajdinjak, F. Mafessoni, L. Skov, B. Vernot, A. Hübner, Q. Fu, E. Essel, S. Nagel, B. Nickel, J. Richter, O. T. Moldovan, S. Constantin, E. Endarova, N. Zahariev, R. Spasov, F. Welker, G. M. Smith, V. Sinet-Mathiot, L. Paskulin, H. Fewlass, S. Talamo, Z. Rezek, S. Sirakova, N. Sirakov, S. P. McPherron, T. Tsanova, J.-J. Hublin, B. M. Peter, M. Meyer, P. Skoglund, J. Kelso, S. Pääbo, Initial Upper Palaeolithic humans in Europe had recent Neanderthal ancestry. Nature 592, 253–257 (2021).

58. N. Doebelin, R. Kleeberg, Profex: a graphical user interface for the Rietveld refinement program BGMN. J. Appl. Crystallogr. 48, 1573–1580 (2015).

59. J. L. Tymoczko, J. M. Berg, G. J. Gatto Jr., L. Stryer, Biochemistry: A Short Course (W. H. Freeman, ed. 4, 2008).

60. W. A. Kibbe, OligoCalc: an online oligonucleotide properties calculator. Nucleic Acids Res. 35, W43–W46 (2007).

