## Supplementary Materials for "A kinetic threshold governs ultrashort DNA preservation in bone mineral"

*Corresponding Authors. Emails: naresh.kumar@wur.nl; Richard.Kimber@manchester.ac.uk


**The PDF file includes:**

Materials and Methods

Figs. S1 to S10

Tables S1 to S4

References (*52–60*)

### Materials and Methods

#### Chemicals and Kits

All chemicals used were at least of analytical grade and used without further purification unless otherwise stated. We used nuclease-free disposables (tubes, pipette tips) and autoclaved glassware (121 °C, 60 min). Calcium chloride dihydrate (certified ACS), calcium nitrate tetrahydrate (certified ACS), di-ammonium hydrogen phosphate (for analysis), ethanol absolute (≥99.9%, certified ACS), isopropanol absolute (≥99.9%, certified ACS), lyophilized powder of DNase I from bovine pancreas (≥85% protein, ≥400 Kunitz units/mg), magnesium chloride hexahydrate (certified ACS), sodium chloride (certified ACS), sodium hydroxide (for analysis), and 0.1 $\mu$m protein low-binding PVDF syringe filters were purchased from Merck. Hydrochloric acid (ACS Plus), ammonia solution (28%), pBR322 plasmid DNA (0.5 $\mu$g/$\mu$L), DreamTaq DNA polymerase (5 U/$\mu$L), and Qubit 1X dsDNA high sensitivity assay kits (including buffer) were supplied by Thermo Fisher Scientific. 4-(2-hydroxyethyl)-1-piperazineethanesulfonic acid (HEPES) (≥99.5%) and Tris-HCl (for molecular biology) were purchased from Carl ROTH. HPLC purified primers for PCR and qPCR (100 $\mu$M) were obtained from Microsynth Austria, while the MinElute PCR Purification Kit was obtained from Qiagen. Protein LoBind nuclease-free tubes (0.5, 1.5 and 2 mL) were supplied by Eppendorf, and nuclease-free LoBind pipette tips were obtained from Biozym. High sensitivity D1000 and D5000 DNA ScreenTapes and their corresponding buffers and ladders were procured from Agilent Technologies.

#### Mineral synthesis and characterization

Biomimetic hydroxyapatite was synthesized using the alkaline precipitation method of Li et al. 2020 (*52*), modified after Singh et al. 2025 (*29*). The mineralogy, particle size distribution (length = 49.2 ± 13.8 nm, width = 20.6 ± 3.8 nm) and specific surface area (222.8 ± 9.6 $m^2$ $g^{-1}$) were characterized by X-ray diffraction (XRD), transmission electron microscopy (TEM) and $N_2$ adsorption using the Brunauer–Emmett–Teller (BET) method, respectively (fig. S1 and table S1).

#### DNA synthesis and characterization

Double-stranded DNA fragments of seven defined lengths—70, 99, 150, 200, 291, 400 and 1000 bp—were synthesized by polymerase chain reaction (PCR) using plasmid pBR322 as a template. The preparation of PCR reaction mixture and thermocycling parameters were adapted from Singh et al. 2025 (*29*). The primers for 99, 400 and 1000 bp DNA fragments were adapted from Singh et al. 2025 (*29*), whereas primers for the 70, 150, 200 and 291 bp fragments were designed in this study. DNA fragments were purified using MinElute PCR Purification Kit (Qiagen, Germany) as per the manufacturer’s instructions and eluted into a solution containing 6 mM HEPES, 60 mM NaCl (pH 7.0). DNA stocks were quantified by UV absorbance ($\varepsilon_{260\ nm} = 0.020\ \text{ng}^{-1} \mu \text{L cm}^{-1}$) (*29*) and stored at −80 °C until use. All DNA solutions showed $A_{260}/A_{280}$ ratios of 1.8–1.9 and $A_{260}/A_{230}$ ratios of 2.0–2.2, indicating no protein and chaotropic salt contamination, respectively. Length, nucleobase composition and melting temperature of synthesized DNA fragments and their corresponding primer sequences are detailed in table S2. Sequences of DNA fragments are provided in table S3. The fragment length of synthesized DNA was confirmed using high sensitivity D1000 ScreenTapes (fig. S2).

#### DNase I preparation

DNase I stock solutions were prepared by dissolving lyophilized powder of DNase I from bovine pancreas (DN25 Sigma-Aldrich, protein ≥85%, ≥400 Kunitz units $mg^{-1}$, molecular weight ~31 kDa) in a solution containing 5 mM $CaCl_2$, 25 mM $MgCl_2$, 30 mM NaCl and 3 mM HEPES (pH 7.0), and quantified using UV absorbance ($\varepsilon_{280\ nm} = 0.00111\ \text{ng}^{-1}\mu\text{L}\,\text{cm}^{-1}$, as per manufacturer’s instruction), aliquoted in single-use 0.5 mL protein low bind tubes, flash frozen by submerging in liquid $N_2$ and stored at −80 °C for up to one month. No degradation of DNA or loss of DNase I activity was observed over the storage period. DNase I activity remained stable during experiments (fig. S5), and the quench procedure terminated its activity within 15 s (fig. S6). All buffer solutions were prepared using ultrapure water (resistivity ≥ 18.2 MΩ·cm), autoclaved and filtered using 0.1 $\mu$m low protein-binding sterile filters.

#### qPCR quantification

*qPCR mixture and thermal profiles.* Each 10 $\mu$L qPCR reaction assay contained 5 $\mu$L of Luna Universal qPCR Master Mix (based on SYBR Green I, New England Biolabs), 0.5 $\mu$L each of 10 $\mu$M forward and reverse primers (500 nM final concentration) for all amplicons, 3 $\mu$L of ultrapure water and 1 $\mu$L of DNA sample. The thermal profile of the two-step qPCR assay for all fragment lengths (70–400 bp) included an initial denaturation (95 °C, 120 s), followed by 30 cycles of denaturation (95 °C, 15 s) and combined annealing and extension (60 °C, 60 s), followed by a high-resolution melt curve analysis (60–95 °C). The analysis was performed on Lightcycler 96 (Roche).

*Calibration curve preparation.* DNA fragments of each length were used to prepare a separate standard calibration curve for respective fragment length, ranging from $1 \times 10^3$ to $1 \times 10^9$ copies $\mu L^{-1}$ by 10-fold serial dilution in ultrapure water. In all qPCR experiments, the six DNA fragments were present together in the same mixture. Each fragment was quantified in a separate singleplex qPCR reaction using an amplicon spanning its full length. Each DNA fragment could be quantified individually without interference from others in the mixture (fig. S3). Fragments shorter than 70 bp were not included in experiments because their qPCR assays did not yield specific amplification owing to primer-dimer formation, consistent with the reported loss of reliable qPCR quantification for very short amplicons (*53*).

*Limit of quantification (LOQ) and amplification efficiencies.* LOQ for 70 and 99 bp DNA was set at $1 \times 10^4$ copies $\mu L^{-1}$ and for 150–400 bp at $1 \times 10^3$ copies $\mu L^{-1}$, where Cq values for no-template controls remained at least 4.3 cycles higher than those of samples at LOQ, ensuring primer-dimer contributed <5% to quantification at this concentration. The amplification efficiencies ranged from 0.97 to 1.09, with $R^2 > 0.99$ for all fragment lengths (fig. S4).

Four of the six fragments occupy non-overlapping regions of the plasmid. The 99 bp (positions 3388–3486) and 200 bp (positions 3467–3666) fragments share a 20 bp terminal sequence (positions 3467–3486). This overlap does not affect quantification. Each of the two fragments carries only one primer-binding site of the other assay, located at its extreme terminus, so neither extension nor exponential amplification can occur. Partially degraded molecules of one fragment likewise cannot contribute signal to the other assay.

The theoretical route for cross-reaction is overlap extension, in which strands of the two fragments anneal through their shared 20 bp sequence and extend to form a 279 bp fragment containing the complete target region of both assays. However, under our qPCR conditions, primers were present at approximately four orders of magnitude higher molar concentration than template molecules, strongly favoring primer–template over fragment–fragment annealing during the early cycles that determine Cq. Moreover, the number of chimeric fragments that can form is capped by the number of non-target molecules present, and only a small fraction of these would be converted. Although a chimeric fragment, once formed, would be amplified exponentially like any other template, its starting abundance is therefore limited by the low efficiency of the overlap-extension event. Any contribution from this pathway is consequently expected to be negligible relative to the total qPCR signal.

#### Enzymatic hydrolysis experiments

*DNA solutions.* Length-dependent hydrolysis of aqueous (Fig. 1C to H) and adsorbed (Fig. 2, A to F) DNA was measured by qPCR using a single equimolar mixture of 70, 99, 150, 200, 291 and 400 bp fragments at $7.5 \times 10^8$ copies $\mu L^{-1}$ (1.25 nM) per fragment. This design exposed all fragment lengths to DNase I simultaneously under identical conditions, allowing direct comparison of their hydrolysis kinetics. For aqueous-phase experiments analyzed by automated gel electrophoresis (Agilent TapeStation; Fig. 1A and B), single 99 or 1000 bp fragments were used separately at a higher DNA concentration of 3.75 nM, which was required for better DNA detection on the electropherogram.

*Adsorption.* For hydrolysis of adsorbed DNA, the equimolar DNA mixture was first adsorbed onto hydroxyapatite (1 mg $mL^{-1}$) in 180 $\mu L$ of solution containing 3 mM HEPES and 30 mM NaCl (pH 7.0) at 20 °C for 1 h, resulting in >99% adsorption of all fragments (fig. S7). Adsorption and hydrolysis were deliberately conducted under different conditions. Adsorption was carried out at low DNA loadings and in the absence of divalent cations to ensure DNA adsorbed primarily as a surface monolayer rather than through cation-bridged multilayers. $Ca^{2+}$ and $Mg^{2+}$, which DNase I requires for structural stability and catalytic activity, respectively, were introduced only at the hydrolysis step.

*Enzymatic hydrolysis*. Hydrolysis was initiated by adding 20 $\mu L$ of DNase I solution to 180 $\mu L$ of aqueous or adsorbed DNA, giving final DNase I concentrations of 2.5–20 pg $\mu L^{-1}$ for aqueous-phase and 20–2000 pg $\mu L^{-1}$ for adsorbed DNA. The DNase I solution also supplied the divalent cations, giving a final composition of 0.5 mM $CaCl_2$, 2.5 mM $MgCl_2$, 30 mM NaCl and 3 mM HEPES (pH 7.0). Hydrolysis reactions were run at 37 °C. Although this exceeds the temperatures at which aDNA is typically preserved, it ensured optimal DNase I activity, which was necessary to resolve length-dependent differences in degradation rates within experimental timescales. The presence of divalent cations and elevated temperature did not affect DNA adsorption, and >99% of each fragment length remained surface-bound (fig. S7). The activity of aqueous DNase I, in the absence of hydroxyapatite, did not decrease within the experimental timeframe (fig. S5).

*Sampling and quenching*. For qPCR analysis, 5 $\mu$L aliquots were withdrawn at various time points over 1 h following DNase I addition and immediately quenched in 45 $\mu$L of solution preheated to 80 °C. The quench solution provided a 1.5-fold molar excess of EDTA over total divalent cations, including $Ca^{2+}$ from hydroxyapatite where present (final concentrations of 0.45 mM for aqueous and 1.8 mM for adsorbed DNA experiments). Quenched samples were then incubated at 70 °C for 1 h. Heating denatured DNase I while EDTA chelated the $Ca^{2+}$ and $Mg^{2+}$ cofactors, together ensuring immediate and complete termination of DNase I activity (fig. S6). In adsorbed DNA experiments, EDTA additionally dissolved the hydroxyapatite, releasing all adsorbed DNA for quantification (fig. S8). For aqueous-phase experiments analyzed by automated gel electrophoresis, 20 $\mu$L aliquots were quenched with 10 $\mu$L of EDTA (3.0 mM final concentration; 1.5-fold molar excess over divalent cations).

*DNA analysis*. Quenched aliquots were further diluted 10-fold for qPCR to reduce the background ion concentrations. The qPCR LOQ was $1 \times 10^{4}$ copies $\mu L^{-1}$ for 70 and 99 bp fragments and $1 \times 10^{3}$ copies $\mu L^{-1}$ for the 150–400 bp fragments, corresponding to $\ln(N/N_0)$ values of −6.62 and −8.92, respectively. For adsorbed DNA, hydrolysis rate constants were determined from the initial linear phase of $\ln(N/N_0)$ versus time, because degradation slowed at later time points owing to progressive adsorptive inactivation of DNase I. For gel electrophoresis, quenched aliquots were analyzed undiluted to determine the fragment-size distribution of hydrolysis products. All experiments were performed in the dark and in duplicate ($n = 2$) unless stated otherwise.

#### Kinetic modeling

During enzymatic hydrolysis, DNA concentration decreases exponentially over time, at a constant DNase I loading (Fig. 1C), consistent with pseudo-first-order kinetics (Eq. S1 to S3). The slope of the linearized plots (Fig. 1D) yields pseudo-first-order rate constants, $k_1$. Since $k_1$ decreases linearly with decreasing fragment length (Fig. 1E), Eq. S1 can be generalized to Eq. S4. Increasing DNase I concentration reveals a systematic and proportional increase in $k_1$ across all fragment lengths (Fig. 1G), while maintaining the linear correlation between $k_1$ and the fragment length (Fig. 1E). Therefore, $k_1$ can also be described by Eq. S5, which upon substitution in Eq. S4 results in a second-order rate law (Eq. S6). Since the second-order rate constant, $k_2$, also decreases linearly with decreasing DNA fragment length (Fig. 1H), Eq. S6 can be modified into Eq. S7.

$$-\frac{\mathrm{d[DNA]}}{\mathrm{dt}} = \mathrm{k_1[DNA]} \qquad \text{(Eq. S1)}$$

$$\mathrm{[DNA]} = \mathrm{[DNA]_0}\ \mathrm{e^{-k_1 t}} \qquad \text{(Eq. S2)}$$

$$\ln\left(\frac{\mathrm{[DNA]}}{\mathrm{[DNA]_0}}\right) = -\mathrm{k_1 t} \qquad \text{(Eq. S3)}$$

$$-\frac{\mathrm{d[DNA]}}{\mathrm{dt}} = \mathrm{k_1'\ l\ [DNA]} \qquad \text{(Eq. S4)}$$

$$\mathrm{k_1} = \mathrm{k_2[DNase\ I]} \qquad \text{(Eq. S5)}$$

$$-\frac{\mathrm{d[DNA]}}{\mathrm{dt}} = \mathrm{k_2[DNA][DNase\ I]} \qquad \text{(Eq. S6)}$$

$$-\frac{\mathrm{d[DNA]}}{\mathrm{dt}} = \mathrm{k_2'}\ l\ \mathrm{[DNA][DNase\ I]} \qquad \text{(Eq. S7)}$$

#### Compilation of published aDNA fragment lengths

Typical fragment lengths (reported median, mean or mode, or range midpoint) of aDNA from 46 skeletal samples (Fig. 2G) were compiled from ref. (*10*), which covers samples up to ~65,000 years old, and from seven landmark studies of older skeletal remains, including successive records for the oldest skeletal DNA sequenced (*1*, *2*, *14*, *54–57*). Following the distinction drawn in ref. (*10*), we included only samples at least 100 years old. The compilation is illustrative and not an exhaustive survey of the literature. The samples span diverse depositional settings (permafrost, caves and temperate open-air sites) as well as museum collections. Only samples from skeletal remains that had not been heated or chemically treated were included. For each sample, we also recorded age, taxon, location and preservation setting. For samples sequenced from both single- and double-stranded libraries, values from the single-stranded libraries were used, because this method recovers short fragments more completely (*55*, *56*). No sequencing data were reanalyzed. The full dataset is given in table S4.

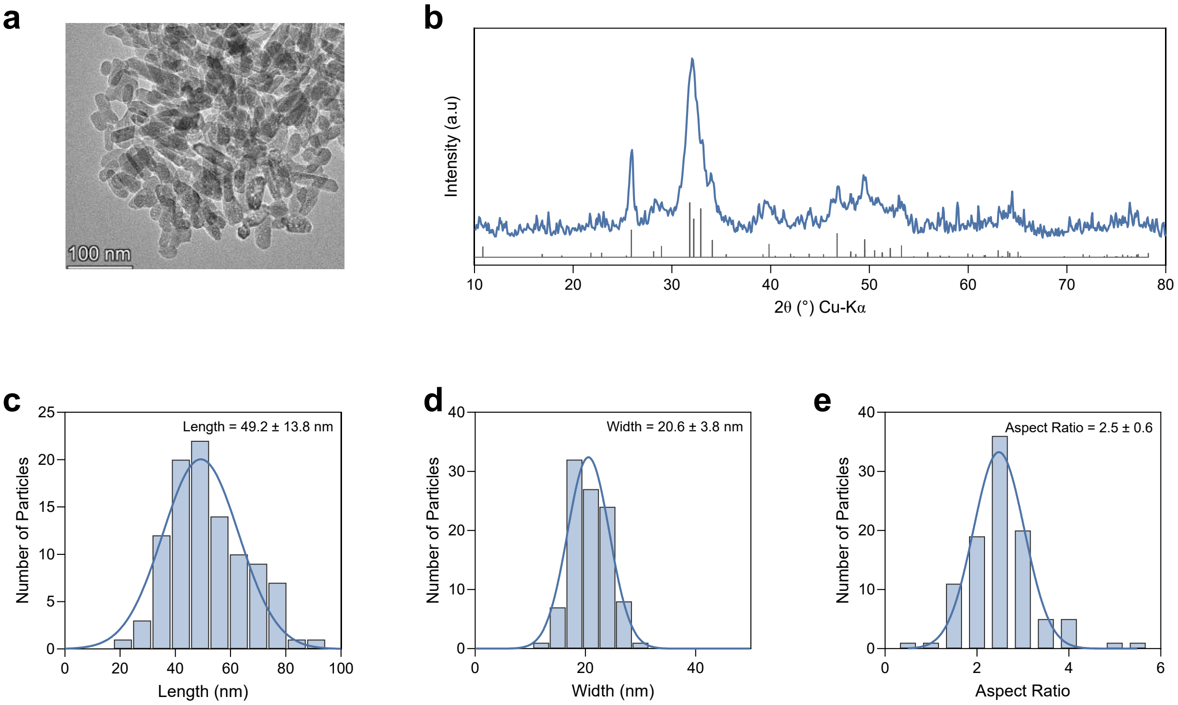


**Fig. S1. Hydroxyapatite characteristics. (A)** Transmission electron microscopy (TEM) images show the tabular morphology of biomimetic hydroxyapatite particles. **(B)** X-ray diffraction (XRD) pattern confirming the mineralogy, where blue lines show measured diffraction pattern and black lines indicate reference mineral spectra using Profex software (*58*). Histograms showing **(C)** length, **(D)** width and **(E)** aspect ratio of hydroxyapatite particles measured from TEM images, with solid lines representing Gaussian fits (n = 100 particles). Mean particle size and standard deviation obtained from the Gaussian fits are indicated in each histogram.

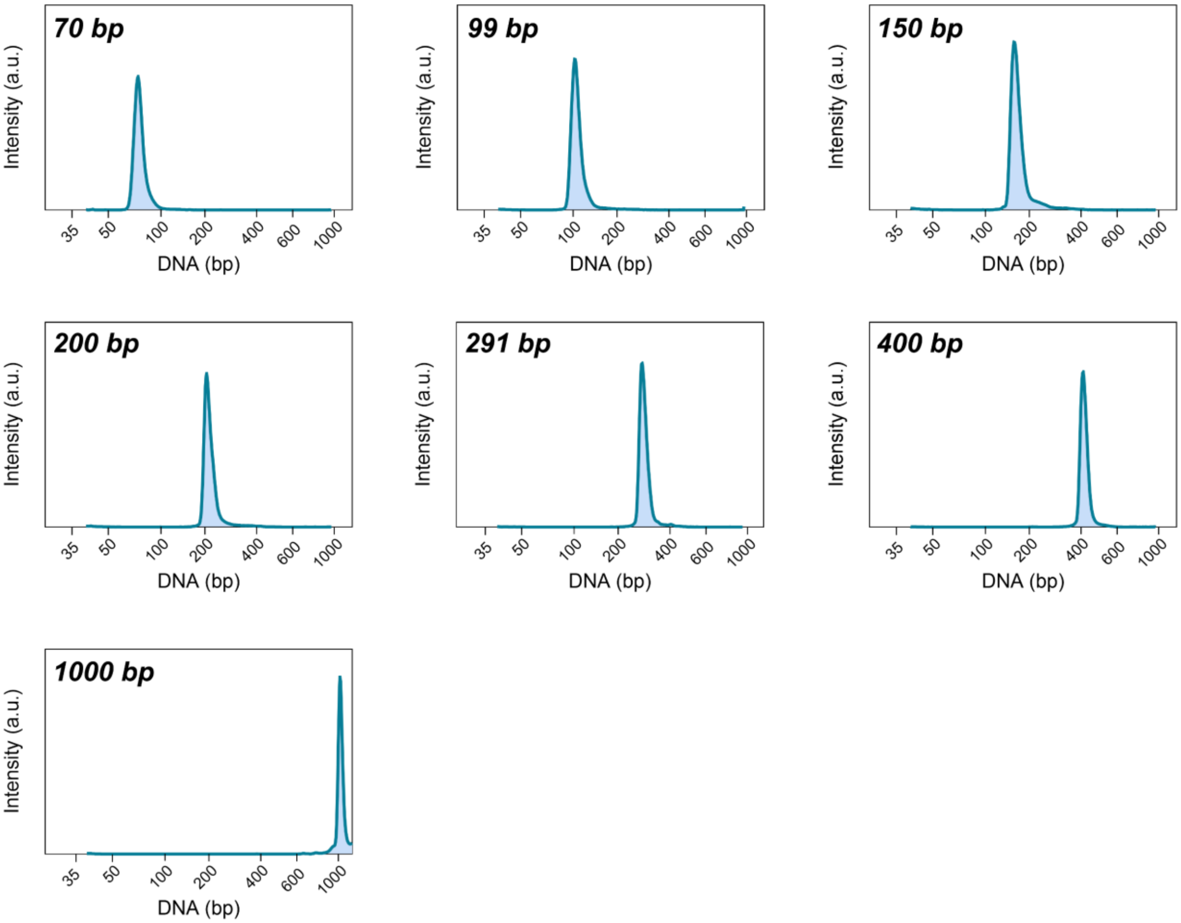


**Fig. S2. Size distribution of DNA fragments.** 1 ng $\mu L^{-1}$ DNA in 3 mM HEPES, 30 mM NaCl, pH 7, measured using an automated gel electrophoresis system on a high sensitivity D1000 ScreenTape. To improve clarity, the raw fluorescence intensity data were re-plotted in GraphPad Prism (version 10.4.1) after the internal standard peaks in the sample images had been aligned with those in the raw data. The internal standards were then omitted from the final plots for simplicity. For all DNA fragments, the measured median lengths fell within ± 10% of the expected values, consistent with the manufacturer's specifications.

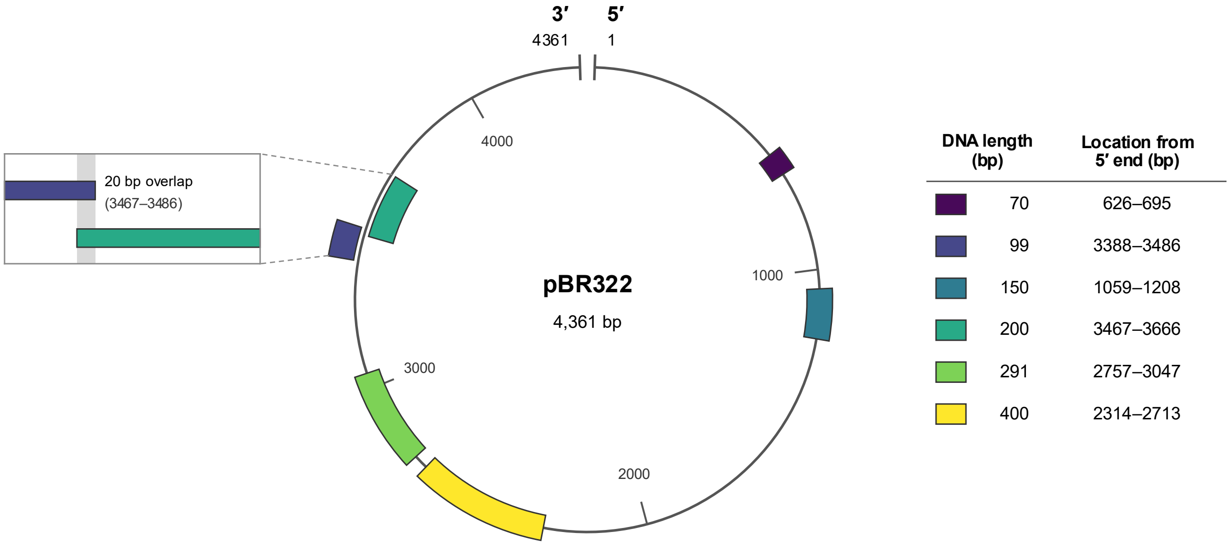


| DNA length (bp) | Location from 5′ end (bp) |
| --- | --- |
| 70 | 626–695 |
| 99 | 3388–3486 |
| 150 | 1059–1208 |
| 200 | 3467–3666 |
| 291 | 2757–3047 |
| 400 | 2314–2713 |

**Fig. S3. Location of the six DNA fragments used for qPCR quantification on the pBR322 template.** Positions are numbered clockwise from the 5′ end. The inset shows the 20 bp sequence shared by the 99 bp and 200 bp fragments (gray shading); these two arcs are offset radially for visibility.

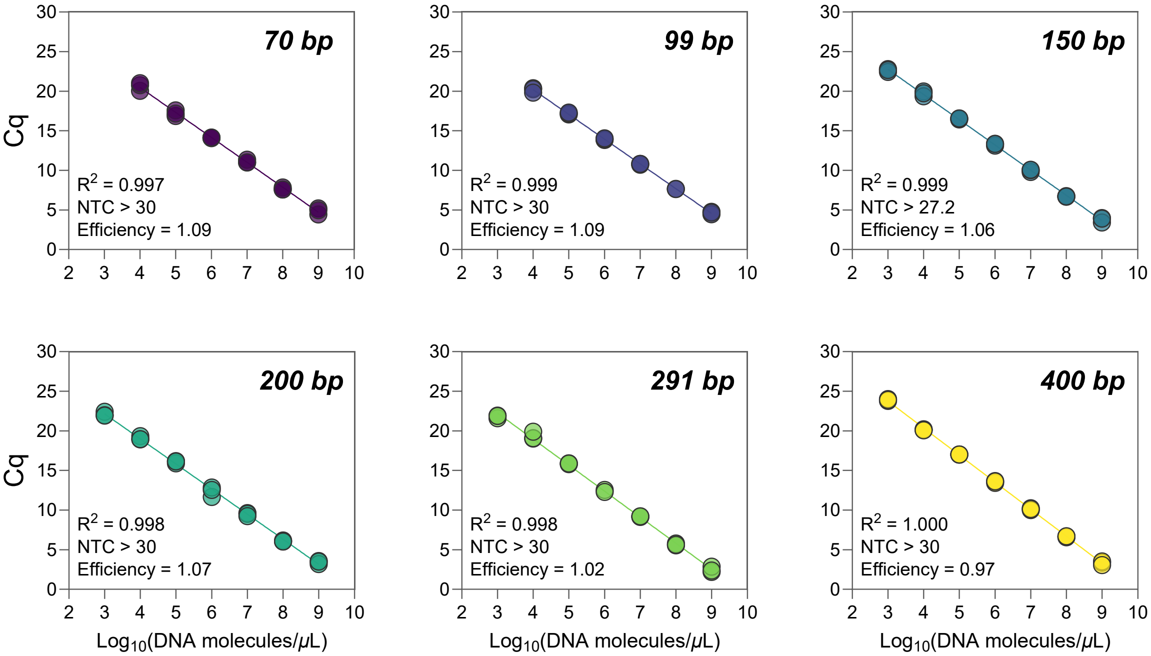


**Fig. S4. qPCR calibration curves** of dsDNA fragments from three independent runs (n = 3) measured separately using 10-fold serial dilution of equimolar mixture of DNA fragments (70, 99, 150, 200, 291 and 400 bp each). Each data point represents an individual replicate from independent runs. The lines represent the linear regression fit for each standard curve.

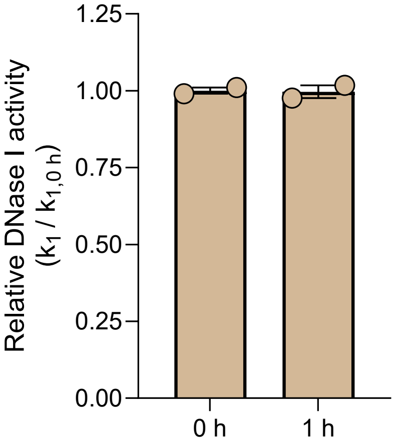


**Fig. S5. Stability of DNase I during experiments**. DNase I was incubated at 37 °C, and enzyme activity was assessed at t = 0 and 1 h by measuring the first-order degradation rate constant ($k_1$) of 400 bp DNA at 37 °C. At each timepoint, a 10 $\mu$L aliquot of the incubated DNase I was withdrawn and mixed with 90 $\mu$L of 400 bp DNA, and DNA degradation was monitored for 15 min. The initial DNA and DNase I concentration after mixing was $7.5 \times 10^8$ copies $\mu L^{-1}$ and 20 pg $\mu L^{-1}$, respectively. DNase I activity remained essentially unchanged after 1 h of incubation. Bar heights represent mean $k_1$ values, and error bars represent range of duplicate measurements (n = 2) run parallelly.

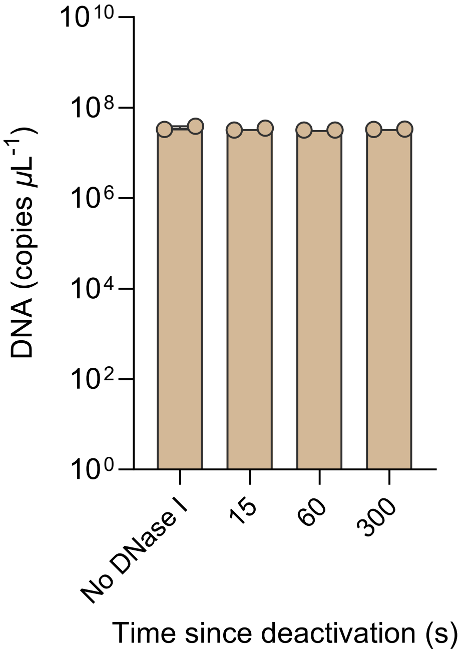


**Fig. S6. Effectiveness of the DNase I deactivation method.** To test how effectively EDTA inhibits DNase I, the enzyme was added to a solution preheated to 80 °C containing EDTA at a 1.5-fold molar excess over the total divalent cation concentration. The mixture was held at 70 °C, matching the conditions used in the enzymatic hydrolysis experiments. Aliquots taken at various times after mixing were incubated with 400 bp DNA at 37 °C for 30 min to measure residual activity. The final DNase I concentration in this assay (2000 pg $\mu L^{-1}$) corresponded to the highest concentration used in the enzymatic hydrolysis experiments. A decrease in DNA concentration relative to the no-enzyme control would indicate incomplete deactivation. DNA concentrations in all aliquots stayed comparable to the no-enzyme control, including the aliquot collected 15 s after mixing. This shows that DNase I activity was effectively suppressed within 15 s. Bar heights represent mean DNA concentration, and error bars represent range of duplicate measurements (n = 2) run parallelly.

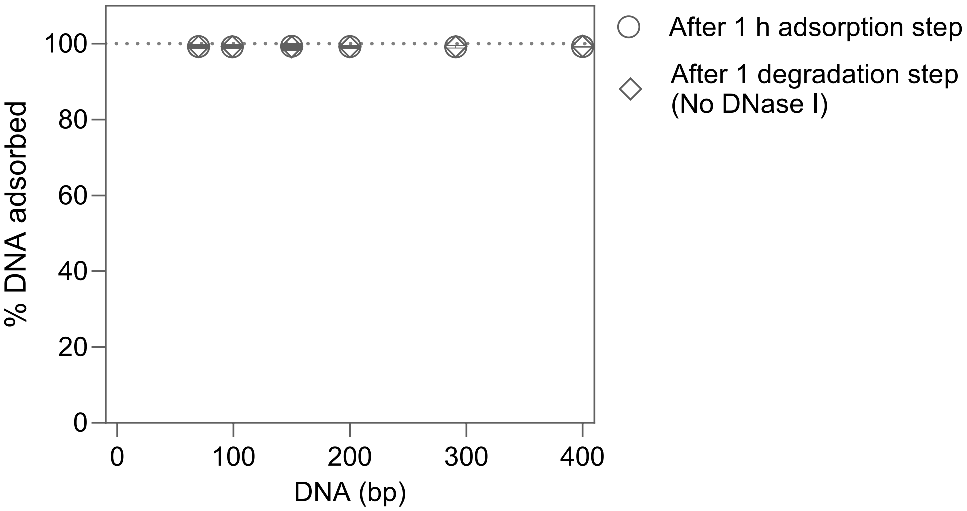



**Fig. S7. DNA adsorption state under enzymatic hydrolysis conditions.** Percentage of DNA (70–400 bp) adsorbed to hydroxyapatite after a 1 h adsorption step in 30 mM NaCl (3 mM HEPES, pH 7) and after a subsequent 1 h incubation at 37 °C in reaction buffer (0.5 mM $CaCl_2$, 2.5 mM $MgCl_2$, 30 mM NaCl, 3 mM HEPES, pH 7; diamonds). All experimental conditions, including DNA concentration, mineral loading, were identical to those of the enzymatic hydrolysis experiments (see materials and methods), except that DNase I was omitted. >99% of DNA remained adsorbed at all fragment lengths, during both incubations, indicating that enzymatic hydrolysis occurred predominantly on mineral-adsorbed DNA. The dotted line indicates 100% adsorption. The symbol represents mean and error bar (within the symbol size) represents range from duplicates (n = 2) run in parallel.

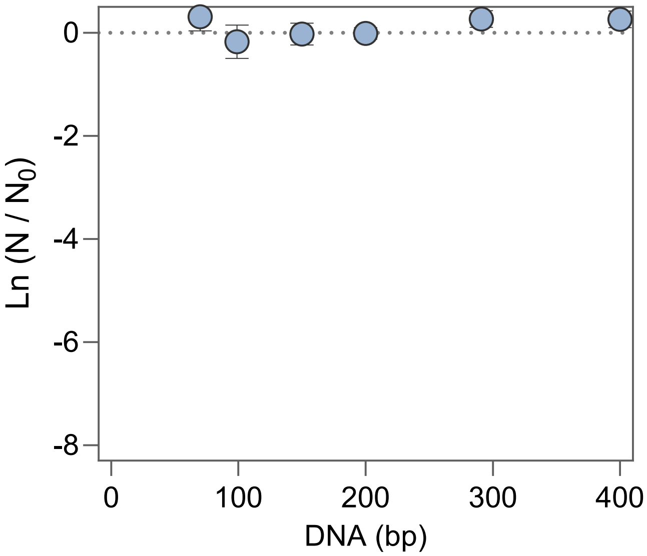


**Fig. S8. DNA recovery from hydroxyapatite.** DNA was recovered via EDTA-mediated dissolution of hydroxyapatite under conditions identical to the enzymatic hydrolysis experiments but in the absence of DNase I. 1.5-fold molar excess of EDTA (2 mM, pH 8) over divalent cations, accounting for both mineral-hosted $Ca^{2+}$ and additional $Ca^{2+}$ and $Mg^{2+}$ cofactors was used. Near-complete recovery across all fragment lengths indicates that DNA recovery was not fragment size-selective and that preferential recovery of specific fragments did not bias the interpretation of surface-mediated enzymatic hydrolysis results. Data points represent the mean, while error bars indicate standard deviation of eight replicates ($n = 8$) run in parallel.

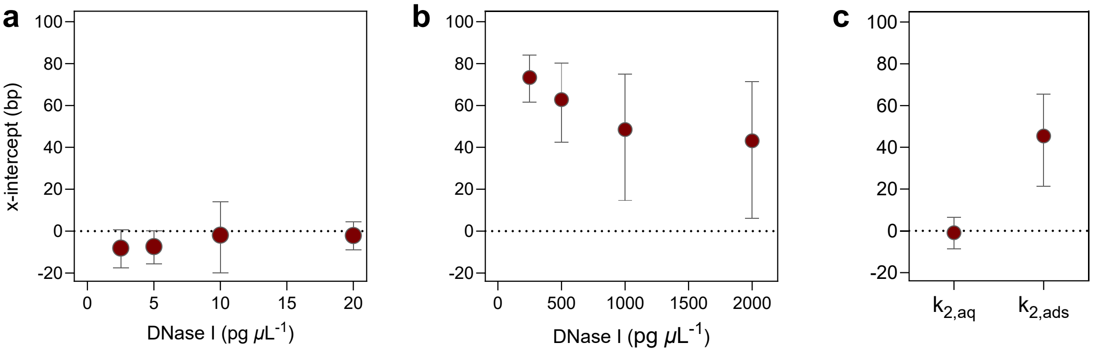


**Fig. S9. x-intercepts of linear regressions of hydrolysis rate constants. (A)** x-intercepts of pseudo-first-order rate constants of aqueous-phase DNA ($k_{1,aq}$) at four DNase I concentrations. **(B)** Intercepts of pseudo-first-order rate constants of DNA adsorbed to hydroxyapatite ($k_{1,ads}$) at four DNase I concentrations. **(C)** Intercepts of second-order rate constants of aqueous ($k_{2,aq}$) and adsorbed ($k_{2,ads}$) DNA, derived from all DNase I concentrations. Intercepts were obtained from unconstrained linear regressions over 70–400 bp. Symbols show fitted intercepts and error bars show 95% confidence intervals. Dotted lines mark 0 bp.

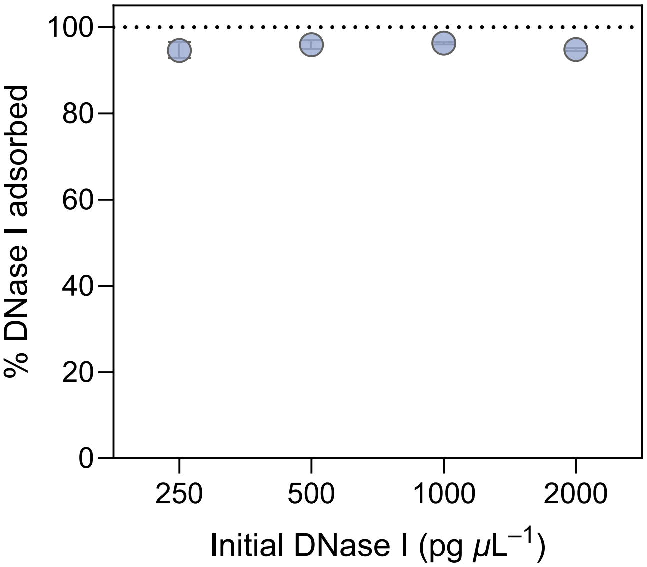


**Fig. S10. Extent of DNase I adsorption to hydroxyapatite during enzymatic hydrolysis experiments**. Percentage of DNase I adsorbed to hydroxyapatite at the four initial loadings used in the hydrolysis experiments (250, 500, 1000 and 2000 pg $\mu L^{-1}$), after 1 h incubation under the same conditions as those experiments. Dissolved DNase I was quantified from its activity: the supernatant was separated and added to an equimolar mix of the 70–400 bp fragments ($7.5 \times 10^8$ copies $\mu L^{-1}$). The first-order rate constant of 400 bp DNA was measured and used to calculate DNase I concentration using the solution-phase second-order rate constants (main text Fig. 1H). Adsorbed DNase I was then calculated by subtracting aqueous phase DNase I from initial DNase I concentration. More than 94% DNase I was adsorbed at every loading. Data shows mean ± range of duplicates (n = 2) run in parallel.

**Table S1. Mineral physicochemical properties.**

| Parameters | Values | Reference |
| --- | --- | --- |
| Specific surface area or SSA ($m^2$ $g^{-1}$) | 222.8 ± 9.6 | (*29*) |
| Point of zero charge or PZC | 7.6 ± 0.1 | (*39*) |
| Length (nm) | 49.2 ± 13.8 | This study |
| Width (nm) | 20.6 ± 3.8 | This study |
| Aspect ratio | 2.5 ± 0.6 | This study |

**Table S2. Physicochemical details of DNA fragments.**

| DNA (bp) | Length (nm)[a] | $T_m$ (°C)[b] | DNA nucleobase (%) | | | | Primer sequence (5′–3′) used for DNA synthesis | Reference |
|---|---|---|---|---|---|---|---|---|
| | | | **A** | **T** | **G** | **C** | | |
| 70 | 23.8 | 76 | 22.9 | 18.6 | 27.1 | 31.4 | Forward: ATGCAGGAGTCGCATAAGGG<br>Reverse: GGAAGGAGCTGACTGGGTTG | This study |
| 99 | 33.6 | 79 | 26.3 | 16.2 | 24.2 | 33.3 | Forward: TACGGGAGGGCTTACCATCT<br>Reverse: TTCCGGCTGGCTGGTTTATT | (*29*) |
| 150 | 51.0 | 82 | 21.3 | 20.0 | 30.7 | 28.0 | Forward: CCAGGCAGGTAGATGACGAC<br>Reverse: CGCCTACAATCCATGCCAAC | This study |
| 200 | 68.0 | 81 | 20.5 | 27.0 | 26.5 | 26.0 | Forward: AATAAACCAGCCAGCCGGAA<br>Reverse: GGGAACCGGAGCTGAATGAA | This study |
| 291 | 98.9 | 82 | 22.0 | 23.4 | 28.2 | 26.5 | Forward: GTGTAGGTCGTTCGCTCCAA<br>Reverse: GCCGGATCAAGAGCTACCAA | This study |
| 400 | 136.0 | 84 | 24.0 | 19.0 | 26.0 | 31.0 | Forward: CGCACAGATGCGTAAGGAGA<br>Reverse: CTTCCCGAAGGGAGAAAGGC | (*29*) |
| 1000 | 340.0 | 85 | 23.9 | 20.7 | 26.3 | 29.1 | Forward: ACCGCCAGTTGTTTACCCTC<br>Reverse: TTGGAGCGAACGACCTACAC | (*29*) |

[a]Length of linear B-form DNA with 0.34 nm distance between base stackings (*59*). [b]Calculated using the nearest neighbor method at 10 nM DNA in 30 mM NaCl (*60*).

**Table S3. Nucleobase sequences of DNA fragments.**

| DNA (bp) | Sequence (5′–3′) |
| --- | --- |
| 70 | ATGCAGGAGTCGCATAAGGGAGAGCGTCGACCGATGCCCTTGAGAGCCTTCAACCCAGTCAGCTCCTTCC |
| 99 | TACGGGAGGGCTTACCATCTGGCCCCAGTGCTGCAATGATACCGCGAGACCCACGCTCACCGGCTCCAGATT<br>TATCAGCAATAAACCAGCCAGCCGGAA |
| 150 | CCAGGCAGGTAGATGACGACCATCAGGGACAGCTTCAAGGATCGCTCGCGGCTCTTACCAGCCTAACTTCG<br>ATCACTGGACCGCTGATCGTCACGGCGATTTATGCCGCCTCGGCGAGCACATGGAACGGGTTGGCATGGATT<br>GTAGGCG |
| 200 | AATAAACCAGCCAGCCGGAAGGGCCGAGCGCAGAAGTGGTCCTGCAACTTTATCCGCCTCCATCCAGTCTA<br>TTAATTGTTGCCGGGAAGCTAGAGTAAGTAGTTCGCCAGTTAATAGTTTGCGCAACGTTGTTGCCATTGCTGC<br>AGGCATCGTGGTGTCACGCTCGTCGTTTGGTATGGCTTCATTCAGCTCCGGTTCCC |
| 291 | GTGTAGGTCGTTCGCTCCAAGCTGGGCTGTGTGCACGAACCCCCCGTTCAGCCCGACCGCTGCGCCTTATCC<br>GGTAACTATCGTCTTGAGTCCAACCCGGTAAGACACGACTTATCGCCACTGGCAGCAGCCACTGGTAACAG<br>GATTAGCAGAGCGAGGTATGTAGGCGGTGCTACAGAGTTCTTGAAGTGGTGGCCTAACTACGGCTACACTAG<br>AAGGACAGTATTTGGTATCTGCGCTCTGCTGAAGCCAGTTACCTTCGGAAAAAGAGTTGGTAGCTCTTGATC<br>CGGC |
| 400 | CGCACAGATGCGTAAGGAGAAAATACCGCATCAGGCGCTCTTCCGCTTCCTCGCTCACTGACTCGCTGCGCT<br>CGGTCGTTCGGCTGCGGCGAGCGGTATCAGCTCACTCAAAGGCGGTAATACGGTTATCCACAGAATCAGGG<br>GATAACGCAGGAAAGAACATGTGAGCAAAAGGCCAGCAAAAGGCCAGGAACCGTAAAAAGGCCGCGTTG<br>CTGGCGTTTTTCCATAGGCTCCGCCCCCCTGACGAGCATCACAAAAATCGACGCTCAAGTCAGAGGTGGCG<br>AAACCCGACAGGACTATAAAGATACCAGGCGTTTCCCCCTGGAAGCTCCCTCGTGCGCTCTCCTGTTCCGAC<br>CCTGCCGCTTACCGGATACCTGTCCGCCTTTCTCCCTTCGGGAAG |
| 1000 | ACCGCCAGTTGTTTACCCTCACAACGTTCCAGTAACCGGGCATGTTCATCATCAGTAACCCGTATCGTGAGC<br>ATCCTCTCTCGTTTCATCGGTATCATTACCCCCATGAACAGAAATCCCCCTTACACGGAGGCATCAGTGACCA<br>AACAGGAAAAAACCGCCCTTAACATGGCCCGCTTTATCAGAAGCCAGACATTAACGCTTCTGGAGAAACTC<br>AACGAGCTGGACGCGGATGAACAGGCAGACATCTGTGAATCGCTTCACGACCACGCTGATGAGCTTTACCG<br>CAGCTGCCTCGCGCGTTTCGGTGATGACGGTGAAAACCTCTGACACATGCAGCTCCCGGAGACGGTCACAG<br>CTTGTCTGTAAGCGGATGCCGGGAGCAGACAAGCCCGTCAGGGCGCGTCAGCGGGTGTTGGCGGGTGTCG<br>GGGCGCAGCCATGACCCAGTCACGTAGCGATAGCGGAGTGTATACTGGCTTAACTATGCGGCATCAGAGCAG<br>ATTGTACTGAGAGTGCACCATATGCGGTGTGAAATACCGCACAGATGCGTAAGGAGAAAATACCGCATCAGG<br>CGCTCTTCCGCTTCCTCGCTCACTGACTCGCTGCGCTCGGTCGTTCGGCTGCGGCGAGCGGTATCAGCTCAC<br>TCAAAGGCGGTAATACGGTTATCCACAGAATCAGGGGATAACGCAGGAAAGAACATGTGAGCAAAAGGCC<br>AGCAAAAGGCCAGGAACCGTAAAAAGGCCGCGTTGCTGGCGTTTTTCCATAGGCTCCGCCCCCCTGACGAG<br>CATCACAAAAATCGACGCTCAAGTCAGAGGTGGCGAAACCCGACAGGACTATAAAGATACCAGGCGTTTCC<br>CCCTGGAAGCTCCCTCGTGCGCTCTCCTGTTCCGACCCTGCCGCTTACCGGATACCTGTCCGCCTTTCTCCCT<br>TCGGGAAGCGTGGCGCTTTCTCATAGCTCACGCTGTAGGTATCTCAGTTCGGTGTAGGTCGTTCGCTCCAA |

### Table S4. Published fragment lengths of ancient DNA from skeletal remains, ordered by sample age.

| No. | Specimen (sample ID) | Location | Preservation setting | Age | Fragment length (bp) | Measure | Reference |
|---|---|---|---|---|---|---|---|
| 1 | Monkey (*Cercopithecus*), bone (2.33) | Museum für Naturkunde Berlin | Museum collection | 100 yr | 54 | Median | (*10*) |
| 2 | Monkey (*Cercopithecus*), bone (2.41) | Museum für Naturkunde Berlin | Museum collection | 117 yr | 52 | Median | (*10*) |
| 3 | Horse (*Equus* caballus) (53) | Sittard, Netherlands | Open-air (temperate) | 500–600 yr | 61 | Median | (*10*) |
| 4 | Horse (*Equus* caballus) (54) | Sittard, Netherlands | Open-air (temperate) | 500–600 yr | 64 | Median | (*10*) |
| 5 | Horse (*Equus* caballus) (55) | Sittard, Netherlands | Open-air (temperate) | 500–600 yr | 56 | Median | (*10*) |
| 6 | Horse (*Equus* caballus) (56) | Sittard, Netherlands | Open-air (temperate) | 500–600 yr | 62 | Median | (*10*) |
| 7 | Horse (*Equus* caballus) (57) | Sittard, Netherlands | Open-air (temperate) | 500–600 yr | 64 | Median | (*10*) |
| 8 | Cow (*Bos taurus*) (77) | Halle, Germany | Open-air (temperate) | 800–900 yr | 66 | Median | (*10*) |
| 9 | Cow (*Bos taurus*) (78) | Halle, Germany | Open-air (temperate) | 800–900 yr | 68 | Median | (*10*) |
| 10 | Cow (*Bos taurus*) (79) | Halle, Germany | Open-air (temperate) | 800–900 yr | 76 | Median | (*10*) |
| 11 | Cow (*Bos taurus*) (80) | Halle, Germany | Open-air (temperate) | 800–900 yr | 66 | Median | (*10*) |
| 12 | Cow (*Bos taurus*) (82) | Halle, Germany | Open-air (temperate) | 800–900 yr | 68 | Median | (*10*) |
| 13 | Horse (*Equus* caballus) (28) | Loebnitz, Germany | Open-air (temperate) | 1,200–1,300 yr | 73 | Median | (*10*) |
| 14 | Horse (*Equus* caballus) (35) | Loebnitz, Germany | Open-air (temperate) | 1,200–1,300 yr | 75 | Median | (*10*) |
| 15 | Horse (*Equus* caballus) (71) | Deersheim, Germany | Open-air (temperate) | 1,400–1,600 yr | 68 | Median | (*10*) |
| 16 | Horse (*Equus* caballus) (124) | Sittard, Netherlands | Open-air (temperate) | 1,730–1,900 yr | 62 | Median | (*10*) |
| 17 | Horse (*Equus* caballus) (126) | Sittard, Netherlands | Open-air (temperate) | 1,730–1,900 yr | 56 | Median | (*10*) |
| 18 | Horse (*Equus* caballus) (127) | Sittard, Netherlands | Open-air (temperate) | 1,730–1,900 yr | 62 | Median | (*10*) |
| 19 | Horse (*Equus* caballus) (118) | Sittard, Netherlands | Open-air (temperate) | 1,900–2,400 yr | 61 | Median | (*10*) |
| 20 | Horse (*Equus* caballus) (120) | Sittard, Netherlands | Open-air (temperate) | 1,900–2,400 yr | 64 | Median | (*10*) |
| 21 | Horse (*Equus* caballus) (121) | Sittard, Netherlands | Open-air (temperate) | 1,900–2,400 yr | 66 | Median | (*10*) |
| 22 | Horse (*Equus* caballus) (122) | Sittard, Netherlands | Open-air (temperate) | 1,900–2,400 yr | 76 | Median | (*10*) |
| 23 | Woolly mammoth (*Mammuthus* primigenius) (Wrangel) | Wrangel Island, Russia | Permafrost[e] | 4.3 ka | 71.7 | Mean | (*2*) |
| 24 | Columbian mammoth (M. columbi) (U) | Wyoming, USA | n.r. | 13.4 ka | 46.2 | Mean | (*2*) |
| 25 | Woolly mammoth (M. primigenius) (Kanchalan) | Chukotka, Russia | Permafrost[e] | 23.9 ka | 45.0 | Mean | (*2*) |
| 26 | Modern human (BK1653) | Bacho Kiro Cave, Bulgaria | Cave | 35,290–34,610 cal BP | 55.0–56.1[a] | Mean | (*57*) |
| 27 | Neanderthal[c] | n.r. | n.r. | ~40 ka | 59 | Median | (*10*) |
| 28 | Neanderthal[c] | n.r. | n.r. | ~40 ka | 69 | Median | (*10*) |
| 29 | Neanderthal[c] | n.r. | n.r. | ~40 ka | 71 | Median | (*10*) |
| 30 | Neanderthal[c] | n.r. | n.r. | ~40 ka | 81 | Median | (*10*) |
| 31 | Mammoth (*Mammuthus* sp.) (V) | Wyoming, USA | n.r. | 42.4 ka | 47.5 | Mean | (*2*) |
| 32 | Modern human (AA7-738)[b] | Bacho Kiro Cave, Bulgaria | Cave | 43,930–42,580 cal BP | 45.1–47.4[a] | Mean | (*57*) |
| 33 | Modern human (BB7-240) | Bacho Kiro Cave, Bulgaria | Cave | 45,550–43,940 cal BP | 50.1–52.0[a] | Mean | (*57*) |

| No. | Specimen (sample ID) | Location | Preservation setting | Age | Fragment length (bp) | Measure | Reference |
|---|---|---|---|---|---|---|---|
| 34 | Modern human (F6-620) | Bacho Kiro Cave, Bulgaria | Cave | ~45 ka | 58.5–59.9[a] | Mean | (*57*) |
| 35 | Modern human (CC7-335) | Bacho Kiro Cave, Bulgaria | Cave | 45,930–44,420 cal BP | 48.7–49.7[a] | Mean | (*57*) |
| 36 | Neanderthal[c] | n.r. | n.r. | ~46 ka | 59 | Median | (*10*) |
| 37 | Woolly mammoth (M. primigenius) (Scotland) | Kilmarnock, Scotland, UK | n.r. | 48.3 ka | 45.9 | Mean | (*2*) |
| 38 | Neanderthal (Altai) | Denisova Cave, Altai, Russia | Cave | >50 ka | 66.2–76.7[a] | Mean | (*56*) |
| 39 | Neanderthal[c] | n.r. | n.r. | ~65 ka | 77 | Median | (*10*) |
| 40 | Denisovan (Denisova 3) | Denisova Cave, Altai, Russia | Cave | 74–82 ka | 40 | Mode | (*55*) |
| 41 | Hominin (Femur XIII) | Sima de los Huesos, Spain | Cave (temperate) | >300 ka | 30–45[d] | Range | (*54*) |
| 42 | Cave bear (*Ursus* deningeri) | Sima de los Huesos, Spain | Cave (temperate) | >300 ka | 38 | Mean | (*14*) |
| 43 | Early woolly mammoth (M. primigenius) (Chukochya) | Chukochya, NE Siberia, Russia | Permafrost[e] | 0.8–0.5 Ma | 41.9 | Mean | (*2*) |
| 44 | Horse (Equus sp.) (Thistle Creek) | Thistle Creek, Yukon, Canada | Permafrost | 0.78–0.56 Ma | 77.5 | Mean | (*1*) |
| 45 | Steppe mammoth-like (M. trogontherii-like) (Adycha) | Adycha River, NE Siberia, Russia | Permafrost[e] | 1.2–0.5 Ma | 47.4 | Mean | (*2*) |
| 46 | Mammoth, divergent lineage (M. trogontherii-like) (Krestovka) | Krestovka River, NE Siberia, Russia | Permafrost[e] | 1.2–1.1 Ma | 48.6 | Mean | (*2*) |

Values are as reported in the source publications; no sequencing data were reanalyzed. n.r., not reported.

[a]Range across sequencing libraries.

[b]Same individual as F6-620.

[c]Specimen not identified in the source; approximate age.

[d]No single value reported; the midpoint is plotted in Fig. 2G.

[e]Assumed from locality.

### References and notes


52. Y. Li, Y. Wang, Y. Li, W. Luo, J. Jiang, J. Zhao, C. Liu, Controllable Synthesis of Biomimetic Hydroxyapatite Nanorods with High Osteogenic Bioactivity. *ACS Biomater. Sci. Eng.* **6**, 320–328 (2020).

53. J. M. Lim, R. Tevatia, R. F. Saraf, Quantitative PCR of Small Nucleic Acids: Size Matters. *ChemistrySelect* **6**, 2975–2979 (2021).

54. M. Meyer, Q. Fu, A. Aximu-Petri, I. Glocke, B. Nickel, J.-L. Arsuaga, I. Martínez, A. Gracia, J. M. B. de Castro, E. Carbonell, S. Pääbo, A mitochondrial genome sequence of a hominin from Sima de los Huesos. *Nature* **505**, 403–406 (2014).

55. M. Meyer, M. Kircher, M.-T. Gansauge, H. Li, F. Racimo, S. Mallick, J. G. Schraiber, F. Jay, K. Prüfer, C. de Filippo, P. H. Sudmant, C. Alkan, Q. Fu, R. Do, N. Rohland, A. Tandon, M. Siebauer, R. E. Green, K. Bryc, A. W. Briggs, U. Stenzel, J. Dabney, J. Shendure, J. Kitzman, M. F. Hammer, M. V. Shunkov, A. P. Derevianko, N. Patterson, A. M. Andrés, E. E. Eichler, M. Slatkin, D. Reich, J. Kelso, S. Pääbo, A High-Coverage Genome Sequence from an Archaic Denisovan Individual. *Science* **338**, 222–226 (2012).

56. K. Prüfer, F. Racimo, N. Patterson, F. Jay, S. Sankararaman, S. Sawyer, A. Heinze, G. Renaud, P. H. Sudmant, C. de Filippo, H. Li, S. Mallick, M. Dannemann, Q. Fu, M. Kircher, M. Kuhlwilm, M. Lachmann, M. Meyer, M. Ongyerth, M. Siebauer, C. Theunert, A. Tandon, P. Moorjani, J. Pickrell, J. C. Mullikin, S. H. Vohr, R. E. Green, I. Hellmann, P. L. F. Johnson, H. Blanche, H. Cann, J. O. Kitzman, J. Shendure, E. E. Eichler, E. S. Lein, T. E. Bakken, L. V. Golovanova, V. B. Doronichev, M. V. Shunkov, A. P. Derevianko, B. Viola, M. Slatkin, D. Reich, J. Kelso, S. Pääbo, The complete genome sequence of a Neanderthal from the Altai Mountains. *Nature* **505**, 43–49 (2014).

57. M. Hajdinjak, F. Mafessoni, L. Skov, B. Vernot, A. Hübner, Q. Fu, E. Essel, S. Nagel, B. Nickel, J. Richter, O. T. Moldovan, S. Constantin, E. Endarova, N. Zahariev, R. Spasov, F. Welker, G. M. Smith, V. Sinet-Mathiot, L. Paskulin, H. Fewlass, S. Talamo, Z. Rezek, S. Sirakova, N. Sirakov, S. P. McPherron, T. Tsanova, J.-J. Hublin, B. M. Peter, M. Meyer, P. Skoglund, J. Kelso, S. Pääbo, Initial Upper Palaeolithic humans in Europe had recent Neanderthal ancestry. *Nature* **592**, 253–257 (2021).

58. N. Doebelin, R. Kleeberg, Profex: a graphical user interface for the Rietveld refinement program BGMN. *J. Appl. Crystallogr.* **48**, 1573–1580 (2015).

59. J. L. Tymoczko, J. M. Berg, G. J. Gatto Jr., L. Stryer, *Biochemistry: A Short Course* (W. H. Freeman, ed. 4, 2008).

60. W. A. Kibbe, OligoCalc: an online oligonucleotide properties calculator. *Nucleic Acids Res.* **35**, W43–W46 (2007).
